# Convergent gene-family turnover along the growth-defense axis in invasive Asteraceae

**DOI:** 10.64898/2026.12.09.772467

**Authors:** Yating Miao, Haoyi Wu, Hongtao Song, Quanbao Zhang, Yidan Chen, Ning Zhang, Jinying Li, Xiaomeng Li, Biru Zhu, Wanjin Liao, Zhen Li, Erli Pang

## Abstract

Understanding the genomic features of plant invasiveness remains a central challenge in evolutionary ecology. Although growth-defense relationships have been extensively investigated at the phenotypic level, whether independently invasive lineages exhibit convergent patterns of genomic evolution along this axis remains poorly understood. Here, we generated a chromosome-level reference genome of *Ambrosia artemisiifolia* from its Chinese invaded range and conducted comparative genomic analyses across 16 Asteraceae species. Five invasive lineages exhibited recurrent expansions of growth-associated gene families and contractions of several defense-associated repertoires. These shared functional patterns were associated with distinct modes of gene duplication, suggesting that similar genomic outcomes may arise through diverse evolutionary routes. Among the expanded gene families in *A. artemisiifolia*, we identified ten nuclear copies of the typically chloroplast-encoded *psbA* gene, four of which exhibited signatures of positive selection. Re-analysis of published transcriptomic data from a common garden experiment encompassing seven Chinese invasive populations spanning 23°–45° N revealed transcriptional activity in seven nuclear *psbA* copies and significantly higher expression in the highest-latitude population than in the lowest-latitude population. No significant negative association was detected between the expression levels of nuclear *psbA* copies and nucleotide-binding leucine-rich repeat (NLR) genes. Our findings reveal shared patterns of gene-family turnover along the growth–defense axis across invasive Asteraceae lineages and highlight the diversity of their associated genomic processes, providing an evolutionary genomic perspective on plant invasiveness. We also provide a comprehensive genomic database for future research (https://cmb.bnu.edu.cn/Ambrosia_artemisiifolia/index.php).

## Introduction

Increased trade and transport, together with climate change, have greatly accelerated the rate of alien species introductions across ecosystems worldwide (Essl et al., 2020; Keller et al., 2011; Runghen et al., 2023). Some introduced species subsequently establish and become invasive, posing substantial threats to local biodiversity, global food security, and even public health (Macedo et al., 2024; Rai and Singh, 2020). Many invasive plant species exhibit traits associated with ecological success, including rapid growth, high reproductive capacity, and pronounced phenotypic plasticity (Feng and Zhu, 2010; Mack, 1996; Mayfield et al., 2021; Vila et al., 2024), underpinned by robust ecological adaptability (Gong et al., 2022). A central question in invasion biology is how certain introduced species achieve this exceptional ecological success across vast geographic ranges (Prentis et al., 2008).

Invasion success can arise through multiple, non-mutually exclusive ecological and evolutionary processes. Genetic admixture and natural selection can facilitate rapid adaptation to novel environments, as evidenced by earlier flowering and enhanced biomass in introduced populations of Spartina alterniflora (Hao et al., 2024). Structural variation and introgression can further contribute to adaptive evolution (Battlay et al., 2025; Battlay et al., 2023; Hodgins et al., 2025; North et al., 2021; Valencia-Montoya et al., 2020; Wilson et al., 2025). For instance, large-scale chromosomal inversions and haploblocks have been associated with climatic adaptation in introduced plant populations (Battlay et al., 2025; Battlay et al., 2023). These findings highlight the diverse evolutionary mechanisms underlying plant invasion success.

Among the evolutionary hypotheses explaining plant invasion success, the Evolution of Increased Competitive Ability (EICA) hypothesis provides a foundational framework for understanding invasive success, proposing that upon escaping specialized natural enemies, introduced plants evolve to reallocate resources from costly defenses to growth or reproduction (Blossey and Notzold, 1995). Although EICA was originally formulated to explain post-introduction evolutionary changes within species, growth–defense relationships also represent a broader dimension of plant ecological strategies (Coley et al., 1985). Phenotypic shifts in growth and defense have been documented within invasive species (Bossdorf et al., 2005; Fukano and Yahara, 2012), while associations between resource acquisition and defense investment have also been observed across species (Endara and Coley, 2011). However, whether independently invasive lineages exhibit recurrent genomic changes in growth- and defense-associated functions remains largely unresolved. Extending this question from population-level phenotypic adaptation to interspecific genomic evolution may reveal whether the growth–defense axis represents a shared dimension of genomic differentiation associated with invasiveness.

Evolutionary convergence provides a framework for investigating how distantly related lineages may arrive at similar ecological strategies through independent evolutionary trajectories (Allard and Kumar, 2026; Stern, 2013). Although comparable invasive phenotypes need not arise through changes in identical genes, recurrent evolutionary changes in functionally related gene families may generate convergence at the level of biological processes (Stern, 2013; Storz, 2016). Gene-family turnover, characterized by expansions and contractions, can reshape the functional repertoire of a genome and potentially influence its capacity for environmental response (Demuth and Hahn, 2009). Investigating these processes across independent invasive lineages therefore offers an opportunity to distinguish lineage-specific genomic changes from recurrent patterns associated with invasion success. Despite the increasing availability of high-quality genomes for invasive plants (Battlay et al., 2023; Bieker et al., 2022; Laforest et al., 2024; Liu et al., 2020), much of our current understanding remains derived from single-species studies of post-introduction microevolution. Whether independently invasive species exhibit convergent gene-family turnover along the growth–defense axis across deeper evolutionary timescales remains an open question.

Asteraceae provides a suitable comparative system for this question because of its substantial phylogenetic diversity and numerous independently invasive lineages comprising 135 taxa listed in official invasive alien plant management lists (Li et al., 2025). Chromosome-level genomic resources are now available for several invasive species, including *A. artemisiifolia* (Battlay et al., 2023; Bieker et al., 2022; Laforest et al., 2024), *Centaurea solstitialis* (Reatini et al., 2024), *Erigeron canadensis* (Laforest et al., 2020), *Lactuca saligna* (Xiong et al., 2023), and *Mikania micrantha* (Liu et al., 2020). Comparative analyses of these invasive lineages and their phylogenetic relatives provide an opportunity to investigate whether invasion success is associated with recurrent patterns of gene-family expansion and contraction.

Within Asteraceae, *A. artemisiifolia,* a globally invasive species native to North America, provides a complementary system for investigating how interspecific genomic patterns relate to population-level transcriptional responses. Since its initial documentation in China during the 1930s (Lu et al., 2023), the species has colonized diverse climatic regions, emerging as a critical threat to both ecological security and public health due to its highly allergenic pollen (Laforest et al., 2024). Its enhanced vegetative growth and biomass accumulation in invaded ranges further make it a relevant system for exploring the genomic and transcriptional dimensions of the growth–defense relationship (Sun and Roderick, 2019). However, existing reference genomes of *A. artemisiifolia* originate from its native range or European invaded populations (Battlay et al., 2023; Laforest et al., 2024). Given the potential genomic differentiation among geographically distinct populations, a reference genome from the Chinese invaded range would provide a more appropriate foundation for integrating comparative genomics with population-level transcriptomic analyses.

Here, we generated a chromosome-level reference genome of *A. artemisiifolia* from its Chinese invaded range and integrated multispecies comparative genomics with previously published population-level transcriptomic data (Hämälä et al., 2020; Yang et al., 2024). Specifically, we addressed three questions: First, do independently invasive Asteraceae lineages exhibit convergent patterns of gene-family expansion and contraction? Second, are these recurrent changes preferentially associated with growth- and defense-related biological functions? Third, how are growth- and defense-associated genes transcriptionally regulated across introduced populations of *A. artemisiifolia*, and does their expression exhibit coordinated or antagonistic relationships? By addressing these questions, our study demonstrates that while interspecific genomic architectures exhibit expansion in growth-associated families and contraction in defense-related repertoires, intraspecific transcriptomic reprogramming proceeds without strict transcriptional coupling between key growth and defense genes during rapid local adaptation.

## Results

### Chromosome-level genome assembly of *A. artemisiifolia*

The Chinese *A. artemisiifolia* nuclear genome assembly totaled 1,069 Mb, compared with an estimated genome size of 1,094 Mb (Table 1). The contig and scaffold N50 values were 31.93 and 55.74 Mb, respectively. The 18 pseudochromosomes ranged from 38 to 74 Mb and totaled approximately 989 Mb, representing 92.55% of the assembled sequence (Supplementary Fig. 1 and Supplementary Table 4). The chloroplast genome assembly was approximately 152 kb long.

**Table 1.** Assembly statistics of the genome of *Ambrosia artemisiifolia* from China.

| Features | Values |
|---|---|
| Chromosome number (2n) | 36 |
| Estimate of genome size (Mb) | 1,094 |
| Total length of assembled genome (Mb) | 1,069 |
| Number of scaffolds | 107 |
| N50 of scaffolds | 55.74 |
| Number of pseudochromosomes | 18 |
| Total length of pseudochromosomes (Mb) | 989 |
| Maximum length of pseudochromosomes (Mb) | 74 |
| Minimum length of pseudochromosomes (Mb) | 38 |
| Number of contigs | 137 |
| N50 of contigs (Mb) | 31.93 |
| GC content (%) | 37.24 |
| Repetitive elements in genome (%) | 52.36 |
| Number of genes | 49,445 |
| Average gene length (bp) | 3,642 |

The nuclear genome assembly recovered 96.4% of embryophyte BUSCOs as complete (Supplementary Table 5). The mapping rates for Illumina paired-end reads and HiFi reads were 96.08% and 99.97%, respectively. The Inspector quality value was 30.85 (approximately 99.9% base-level accuracy), and the LTR Assembly Index was 25.52.

Repetitive sequences accounted for 52.36% of the assembly (Fig. 1a and Supplementary Table 7). We annotated 49,445 protein-coding genes, of which 47,259 (95.58%) received a functional annotation in at least one database (Fig. 1a and Supplementary Tables 8 and 9).

**Fig. 1.**
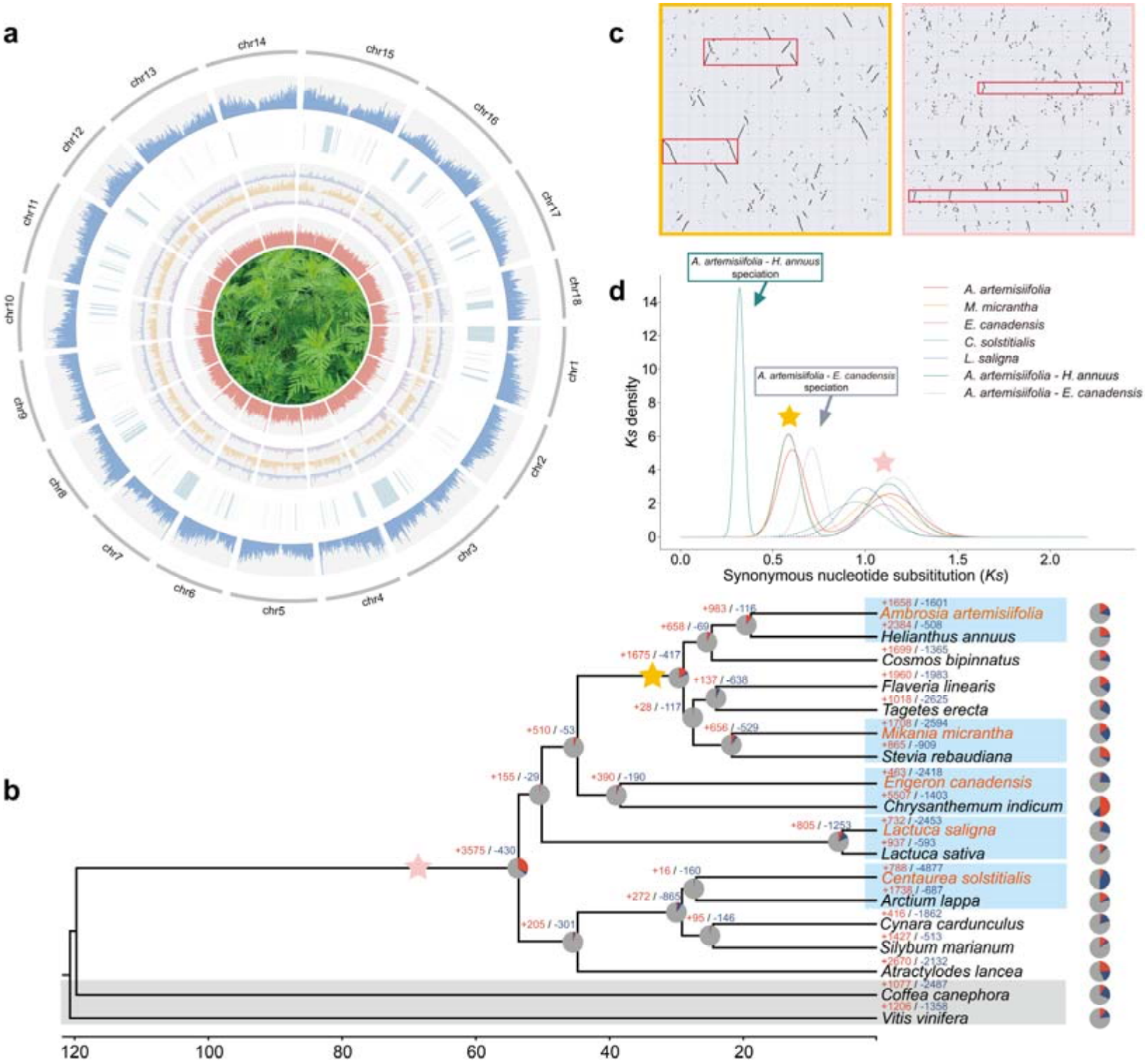
Genomic landscape of *Ambrosia artemisiifolia* and gene family dynamics in Asteraceae. (a) Circos plot of the genome of *A. artemisiifolia*. From the outermost to the innermost tracks, the plot shows chromosomes, gene density, structural differences relative to the North American reference genome, and transposable element (TE) density. These structural variations include genomic positions of inversions, insertion density, duplication density, and translocation density across chromosomes. (b) Gene family expansion and contraction across the phylogeny of Asteraceae. The phylogenetic tree was constructed using 112 single-copy gene families from 16 Asteraceae and two outgroup species, showing the dynamics of gene family evolution across all lineages. Lineages highlighted with a blue background represent the five focal invasive species in orange and their closely related comparator species in black. Numbers in red and blue on each branch indicate the number of expanded and contracted gene families, respectively. Pie charts at each node summarize the relative proportions of expanded (red), contracted (blue) and unchanged (gray) gene families. The pink star denotes whole-genome triplication (WGT), and the yellow star denotes whole-genome duplication (WGD). (c) Dot plots of orthologs between *Erigeron canadensis* and *A. artemisiifolia* as well as between *Vitis vinifera* and *E. canadensis*. Genome-wide collinearity was examined between *E. canadensis* and *A. artemisiifolia* (left) as well as between *V. vinifera* and *E. canadensis* (right). Representative syntenic regions are highlighted by red boxes. The *E. canadensis–A. artemisiifolia* comparison shows duplicated syntenic blocks, supporting a whole-genome duplication event, whereas the *V. vinifera–E. canadensis* comparison displays multiple corresponding syntenic blocks, consistent with a whole-genome triplication event. (d) Distribution of synonymous substitutions per synonymous site (Ks). The plot shows the *Ks* distribution for paralogous gene pairs retained on collinear blocks within the genomes of *A. artemisiifolia*, *Mikania micrantha*, *E. canadensis*, *Centaurea solstitialis*, and *Lactuca saligna*, along with orthologous pairs for *A. artemisiifolia*–*Helianthus annuus* and *A. artemisiifolia*–*E. canadensis*. Solid lines denote species within the Heliantheae alliance, whereas dashed lines indicate species outside this group. Distinct peaks, indicated by stars, correspond to WGT and WGD. The x-axis represents the *Ks* values, and the y-axis represents the density.

### Shared patterns of gene-family turnover across invasive Asteraceae lineages

We identified 60,080 homologous gene families across the 16 Asteraceae species and two outgroups (*Coffea canephora* and *Vitis vinifera*; Supplementary Table 1). Our comparisons focused on five invasive species (*Ambrosia artemisiifolia*, *Centaurea solstitialis*, *Erigeron canadensis*, *Lactuca saligna*, and *Mikania micrantha*), with *Helianthus annuus*, *Arctium lappa*, *Chrysanthemum indicum*, *Lactuca sativa*, and *Stevia rebaudiana* as their respective comparator species. The remaining six Asteraceae species provided broader phylogenetic context for these comparisons. The species tree inferred from 112 single-copy orthologous gene families was consistent with previously reported phylogenetic relationships (Zhang et al., 2021). Within the Heliantheae alliance, *A. artemisiifolia* and *H. annuus* formed a clade sister to the Eupatorieae lineage represented in our dataset (Fig. 1b).

Consistent with previous findings (Liu et al., 2020), the synonymous substitution (*Ks*) distributions of collinear paralogs supported a whole-genome duplication (WGD) event preceding the diversification of the Heliantheae alliance and an ancestral whole-genome triplication (WGT) event preceding the diversification of Asteraceae (Fig. 1c-d).

We retained 11,402 gene families for evolutionary analysis. Extensive expansions were inferred along the ancestral branches of Asteraceae (>3,500 families) and the Heliantheae alliance (>1,600 families), consistent with the aforementioned WGT and WGD events (Fig. 1b–d). Across the five phylogenetically paired contrasts, invasive species exhibited expansion-to-contraction ratios close to or below 1, which were significantly lower than those of their comparison species (phylogenetic ANOVA, Benjamini–Hochberg-adjusted P = 0.001; Fig. 2a). These results revealed a consistent shift toward lower expansion-to-contraction ratios across the five invasive lineages.

**Fig. 2.**
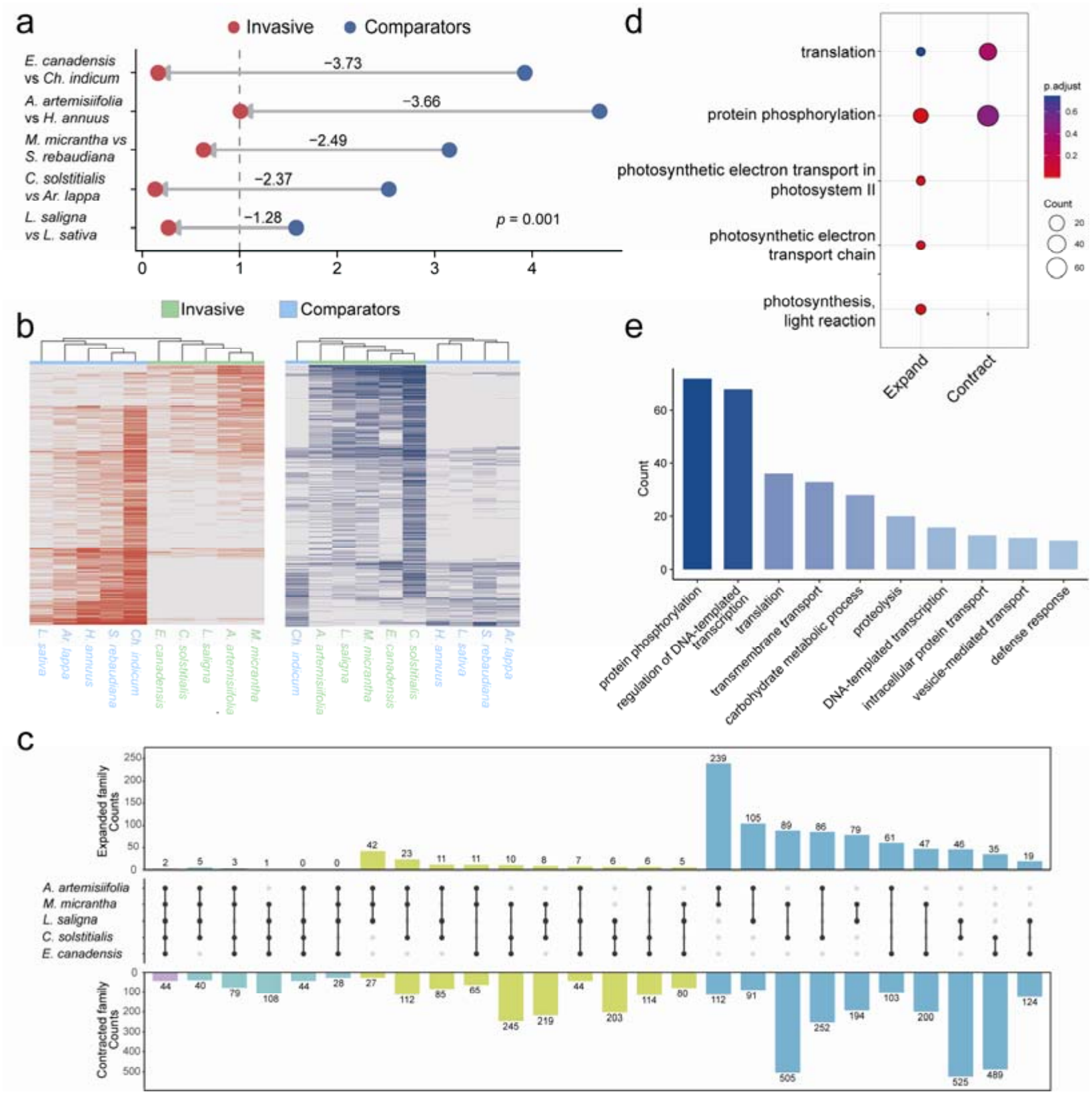
Patterns of gene family changes and functional landscapes of expansions and contractions shared among invasive species. (a) Comparison of expanded-to-contracted gene family ratios between invasive species and the selected comparison species. The x-axis represents the ratio of expanded to contracted gene families for each tested species. Each contrast compares an invasive species with a selected comparison species: *Erigeron canadensis* vs. *Chrysanthemum indicum*, *Ambrosia artemisiifolia* vs. *Helianthus annuus*, *Mikania micrantha* vs. *Stevia rebaudiana*, *Centaurea solstitialis* vs. *Arctium lappa*, and *Lactuca saligna* vs. *Lactuca sativa*. Red and blue represent invasive and comparison species, respectively. Horizontal lines connect each species contrast, with values denoting the difference in expanded-to-contracted ratios between the two members of each pair. The vertical dashed line indicates a ratio of 1, which corresponds to equal numbers of expanded and contracted gene families. Differences in expanded-to-contracted ratios between the two species categories were tested using a simulation-based phylogenetic ANOVA (*P* = 0.001). (b) Hierarchical clustering heatmap of expanded gene families (left) and contracted gene families (right). Hierarchical clustering was performed using all expanded or contracted gene families across the 10 focal Asteraceae species. Green: invasive species; blue: comparison species. (c) Shared and species-specific expanded (upper panel) and contracted (lower panel) gene families. The horizontal bar chart on the left indicates the total number of gene families in each category for each species or shared set. The vertical bar chart above the matrix shows intersection sizes, and filled circles indicate the species contributing to each intersection. (d) Gene Ontology (GO) enrichment of expanded and contracted gene families. The x-axis represents gene family categories, and the y-axis shows GO biological-process terms. Dot size indicates gene counts, and color represents adjusted P values. (e) GO biological-process annotation counts for contracted gene families shared by at least three invasive species.

Of the 11,402 gene families, 9,194 families exhibited expansion and 8,519 exhibited contraction in at least one of the ten focal species. Hierarchical clustering based on gene-family expansion profiles separated the invasive and comparison species into two distinct groups (Fig. 2b). Clustering based on contraction profiles revealed a similar pattern, with the exception of *Chrysanthemum indicum,* which clustered with the invasive species (Fig. 2b). The broadly consistent clustering patterns indicated that the invasive lineages shared signatures of gene-family turnover that distinguished them from most of their comparison species.

Despite extensive lineage-specific variation, two gene families were consistently expanded and 44 were consistently contracted across all five invasive species (Fig. 2c). Although relatively few gene families exhibited shared directional changes, contractions predominated among these families. These recurrent patterns of gene-family turnover across phylogenetically distinct invasive lineages prompted further examination of their functional commonalities.

### Growth-associated functions among recurrently expanded gene families

Beyond the gene families consistently expanded across all five invasive species, recurrent expansions in at least three invasive lineages revealed broader functional commonalities. GO enrichment analysis identified significant enrichment of terms associated with protein phosphorylation and photosynthesis-associated processes (Fig. 2d). Pfam annotations further identified members of the photosynthetic reaction center protein family (Photo_RC, PF00124) and proteins containing the RuBisCO large-subunit catalytic domain (RuBisCO_large, PF00016), as well as eIF4G-like translation initiation factors (Supplementary Fig. 2). These recurring functional annotations were predominantly associated with photosynthesis, protein synthesis, and regulatory processes.

Recurrent expansions also extended to gene families associated with secondary metabolite biosynthesis and environmental sensing, including cytochrome P450s, terpene synthases (TPS), receptor-like kinases (Chen et al., 2011; Nelson and Werck-Reichhart, 2011; Zhu et al., 2023), G-type lectin S-receptor-like serine/threonine-protein kinases, and eIF4G-like translation initiation factors (Chen et al., 2014; Sun et al., 2013) (Supplementary Fig. 2). Notably, the PP2C/PPM-type phosphatase family, associated with signal transduction, abscisic acid (ABA) signaling, and developmental regulation (Ghanizadeh et al., 2025; Sakib et al., 2024), was consistently expanded across all five invasive species (Supplementary Fig. 2).

Collectively, these recurrent expansions encompassed gene families associated with photosynthesis, translation, secondary metabolism, and signaling, revealing shared functional patterns related to resource acquisition, growth regulation, and environmental responses across invasive Asteraceae lineages.

### Defense-associated functions among recurrently contracted gene families

In contrast to the recurrently expanded gene families, those contracted in at least three of five invasive species showed no significant enrichment for photosynthesis-related GO terms, with translation-related processes representing the principal enriched category (Fig. 2d). Notably, defense responses ranked tenth in annotation frequency, and included seven gene families with annotated roles in plant immunity (Fig. 2e, Supplementary Fig. 3). Although defense-related functions were not the predominant enriched category, they represented a recurring functional component of the contracted gene families across invasive lineages.

Among the 44 gene families consistently contracted across all five invasive species, several were associated with plant defense and stress response. These included pathogen-responsive β-1,3-glucanase (Perrot et al., 2022), AP2/ERF transcription factors (Gutterson and Reuber, 2004), UDP-glycosyltransferases (UGTs) (Guan et al., 2024) and aquaporins (Verma et al., 2014). These recurrent contractions encompassed gene families associated with pathogen responses, stress signaling, secondary metabolite modification, and cellular homeostasis.

Consistent with the recurrent contractions of defense-associated gene families, comparisons of nucleotide-binding leucine-rich repeat (NLR) repertoires revealed that invasive species possessed fewer NLR gene copies than their comparison species in four of the five phylogenetically paired contrasts, with the *C. solstitialis*-*Ar. lappa* comparison representing the sole exception (Supplementary Fig. 4). Notably, *Ar. lappa* exhibited a relatively small NLR repertoire, whereas its significantly expanded gene families included genes associated with phenylpropanoid biosynthesis and phenolic defense. Despite this exception, the lower NLR copy numbers observed in four independent contrasts revealed a recurring difference in immune-receptor repertoires between invasive and comparison species.

Collectively, the recurrent expansion of gene families associated with growth and metabolism, together with the contraction of those associated with defense, revealed shared directional patterns of gene-family turnover along the growth-defense axis across the sampled invasive Asteraceae lineages.

### Distinct duplication modes underlie recurrent gene family expansions

The recurrent expansions of growth-associated gene families across invasive Asteraceae lineages raised the question of whether these shared functional patterns arose through similar gene duplication mechanisms. Although *A. artemisiifolia* is phylogenetically closer to *H. annuus*, the two species shared only 157 expanded families, compared with 325 expanded between *A. artemisiifolia* and the more distantly related invasive species *M. micrantha* (Fig. 3a). Among significantly accelerated gene-family expansions (*P* < 0.05)(Mendes et al., 2020), 36 families were shared between *A. artemisiifolia* and *M. micrantha*, whereas none were shared between *A. artemisiifolia* and *H. annuus* (Fig. 3a). The accelerated expansions shared by the two invasive species were significantly enriched in biological processes associated with photosynthesis and stimulus response (Fig. 3c, Supplementary Fig. 5), consistent with the functional patterns of recurrent expansions identified across invasive Asteraceae.

**Fig. 3.**
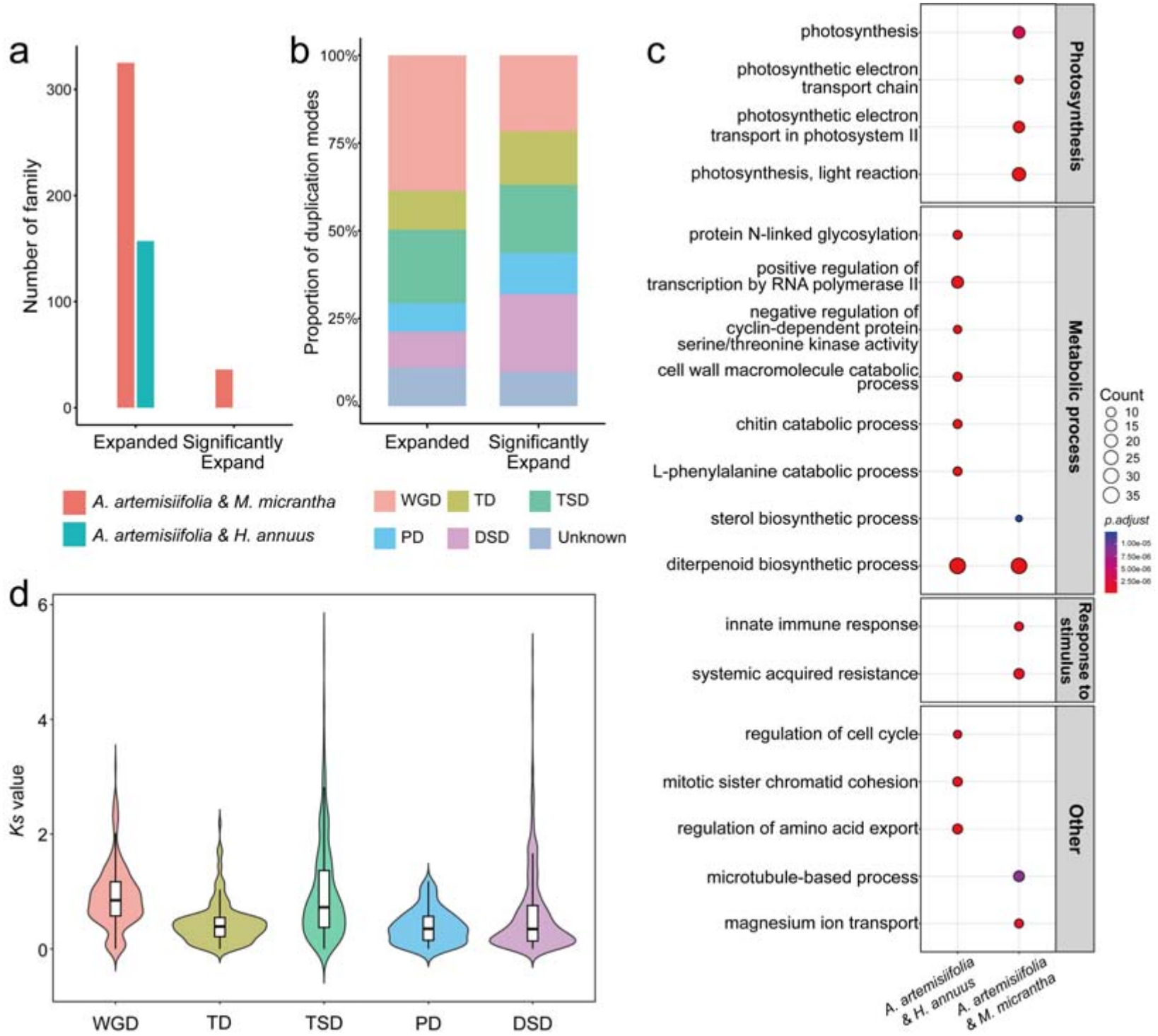
Expanded gene families in *Ambrosia artemisiifolia*. (a) The number of shared expanded families. The numbers of both the expanded and significantly expanded families shared by *A. artemisiifolia* and *Mikania micrantha* are greater than those shared by *A. artemisiifolia* and *Helianthus annuus*. (b) Gene duplication modes in expanded families from *A. artemisiifolia.* WGD: whole genome duplication; TD: tandem duplication; TSD: transposed duplication; PD: proximal duplication; DSD: dispersed duplication. (c) GO enrichment analysis of genes in the shared expanded families. (d) Distributions of Ks values by gene duplication mode. The y-axis shows Ks, and violin width represents the density of observations.

In *A. artemisiifolia,* duplicated genes within expanded families were associated with five duplication modes: WGD, tandem duplication (TD), transposed duplication (TSD), proximal duplication (PD), and dispersed duplication (DSD). Of the 8,227 genes in expanded gene families, 3,175 (38.59%) were classified as WGD-derived, representing the largest contribution of any individual duplication mode (Fig. 3b). However, the relative contributions of duplication modes differed markedly among genes in families exhibiting accelerated expansion. Of the 1,855 genes in these families, 402 were classified as WGD-derived, 283 as TD-derived, 361 as TSD-derived, 217 as PD-derived, and 413 as DSD-derived (Fig. 3b). Compared with the overall expanded gene set, accelerated expansions contained a lower proportion of WGD-derived genes and a greater collective contribution from small-scale duplication modes.

The duplication modes also differed in their Ks distributions and associated biological functions. WGD-derived genes exhibited the highest *Ks* values and were enriched in regulatory and developmental processes, whereas DSD-derived genes exhibited the lowest *Ks* values and were significantly enriched in photosynthetic light reactions and electron transport (Fig. 3d; Supplementary Fig. 6). TD-derived genes were enriched in defense- and immunity-related processes, PD-derived genes in both defense- and growth-related processes, and TSD-derived genes in metabolic and signaling pathways (Supplementary Fig. 6). These contrasting temporal and functional profiles indicated that different duplication modes contributed to distinct components of expanded families in *A. artemisiifolia*.

Across the remaining four invasive species, the relative contributions of duplication modes to accelerated gene-family expansions varied considerably (Supplementary Fig. 7). Similar to *A. artemisiifolia, M. micrantha* exhibited a reduced contribution from WGD and an increased contribution from DSD within accelerated families relative to the overall expanded gene set (Supplementary Fig. 7). In contrast, TD and TSD made greater contributions to accelerated expansions in the other three species (Supplementary Fig. 7). Thus, despite recurrent expansions of functionally related gene families across invasive Asteraceae lineages, their expanded gene repertoires were associated with distinct duplication modes, revealing shared functional patterns arising through diverse genomic routes.

### Nuclear expansion and positive selection of *psbA* in *A. artemisiifolia*

Against the broader pattern of recurrent expansions of photosynthesis-associated gene families across invasive Asteraceae lineages, a notable finding among the expanded gene families in *A. artemisiifolia* was the presence of multiple nuclear copies of *psbA*. This gene typically resides in the chloroplast genome and encodes the D1 protein, a core component of the photosystem II (PSII) reaction center (Inagaki, 2022) (Fig. 4a). A total of ten distinct *psbA* homologs were identified in the nuclear genome assembly of *A. artemisiifolia*. All ten copies were supported by long-read sequencing coverage (Supplementary Fig. 8), and their presence was further verified by PCR amplification (Fig. 4b; Supplementary Fig. 9). Despite variation in gene length and structure, the predicted protein sequences exhibited high conservation within a core region (Supplementary Fig. 10).

**Fig. 4.**
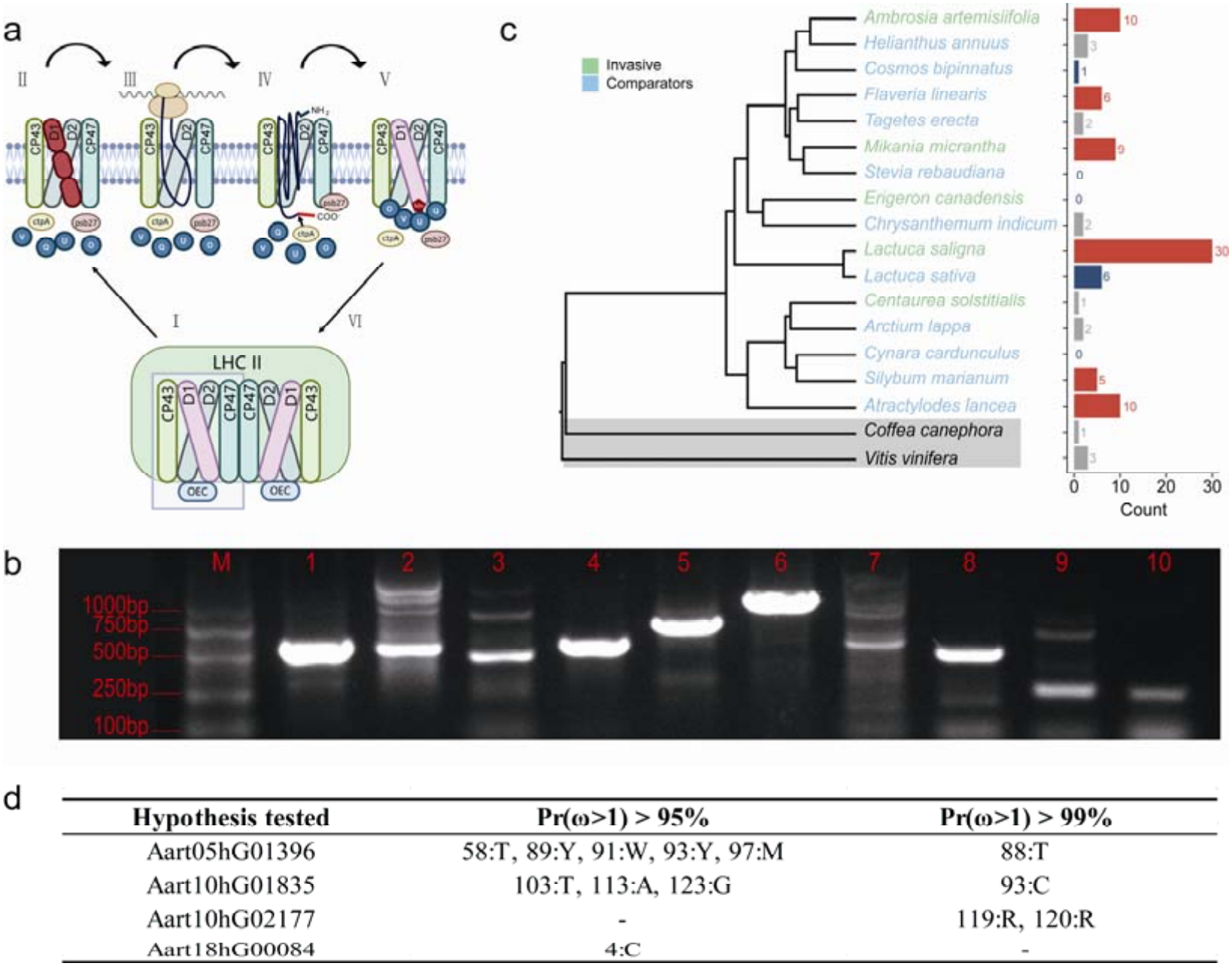
Nuclear-localized *psbA* genes in *Ambrosia artemisiifolia*. (a) Model for the PSII photoinhibition repair cycle.□. Schematic of the light reaction center.□. Damage and degradation of the D1 protein in the PSII complex;□. Initiation of D1 translation and co-translational assembly of the newly synthesized D1 chain into the D1-deficient PSII core monomer; . C-terminal processing of the pD1 protein (*ctpA*);□. Post-translational assembly of PSII core subunits and the oxygen-evolving complex (OEC);□. The repaired and complete PSII monomer resumes its function. **(b)** PCR validation of the ten *psbA* genes. M, D2000 marker; 1, *Aart05hG01396*; 2, *Aart10hG01835*; 3, *Aart18hG00084*; 4, *Aart05hG00528*; 5, *Aart11hG02668*; 6, *Aart14hG02230*; 7, *Aart15hG01439*; 8, *Aart16hG00113*; 9, *Aart16hG00351*; 10, *Aart10hG02177*. (c) Distribution of *psbA* gene copy numbers across the investigated Asteraceae species. Species with significantly increased *psbA* gene copy numbers are highlighted in red, while those with significant contraction are shown in blue; species within the gray box represent outgroup taxa. **(d)** Amino acids under positive selection in four ragweed *psbA* genes.

Phylogenetic analyses of chloroplast and nuclear *psbA* homologs across the 18 analyzed species revealed a complex evolutionary pattern, potentially involving plastid-to-nucleus transfer, subsequent gene duplication, or a combination of both processes (Fig. 4c, Supplementary Fig. 11). The widespread occurrence of nuclear *psbA* homologs across Asteraceae indicated that nuclear integration of *psbA* was not restricted to *A. artemisiifolia*. Signatures of positive selection were detected in four of the ten nuclear *psbA* copies identified in the Chinese *A. artemisiifolia* reference genome, with 13 candidate amino acid sites under positive selection (Fig. 4d; Supplementary Table 11). Most of these sites were located within α-helical regions or adjacent loops in the predicted structures (Supplementary Fig. 14).

We identified 25,785 structural variants (SVs) between the Chinese and North American reference assemblies, including 10,167 duplications, 6,060 insertions, 384 inversions, and 9,174 translocations. Approximately 78.66% of the genome sequence aligned between the two assemblies (Fig. 1a and Supplementary Fig. 12). Eight of the ten nuclear *psbA* copies in the Chinese reference assembly mapped to corresponding syntenic or rearranged regions in the North American assembly (Supplementary Table 10). Counterparts of the remaining two copies were detected by homology-based prediction (Supplementary Fig. 13 and Supplementary Table 10). Both reference assemblies thus harbored ten putative nuclear *psbA* homologs, suggesting that the expanded repertoire may have predated the introduction of *A. artemisiifolia* into China.

Collectively, these results revealed the widespread occurrence of nuclear *psbA* homologs across Asteraceae, the presence of multiple copies in *A. artemisiifolia*, and signatures of positive selection in individual copies. These findings prompted further examination of the transcriptional activity of the nuclear *psbA* copies in invasive populations.

### Transcriptional variation of nuclear *psbA* copies and their expression relationships with NLR genes

Of the ten nuclear *psbA* copies identified in *A. artemisiifolia*, seven showed detectable expression in at least one of the seven Chinese invasive populations under common garden conditions, including three copies exhibiting signatures of positive selection. The expressed copies were grouped according to the presence or absence of positive selection signatures. Both groups exhibited positive but statistically nonsignificant relationships between expression levels and latitude (*P* = 0.052 and *P* = 0.082, respectively; Fig. 5a).

**Fig. 5.**
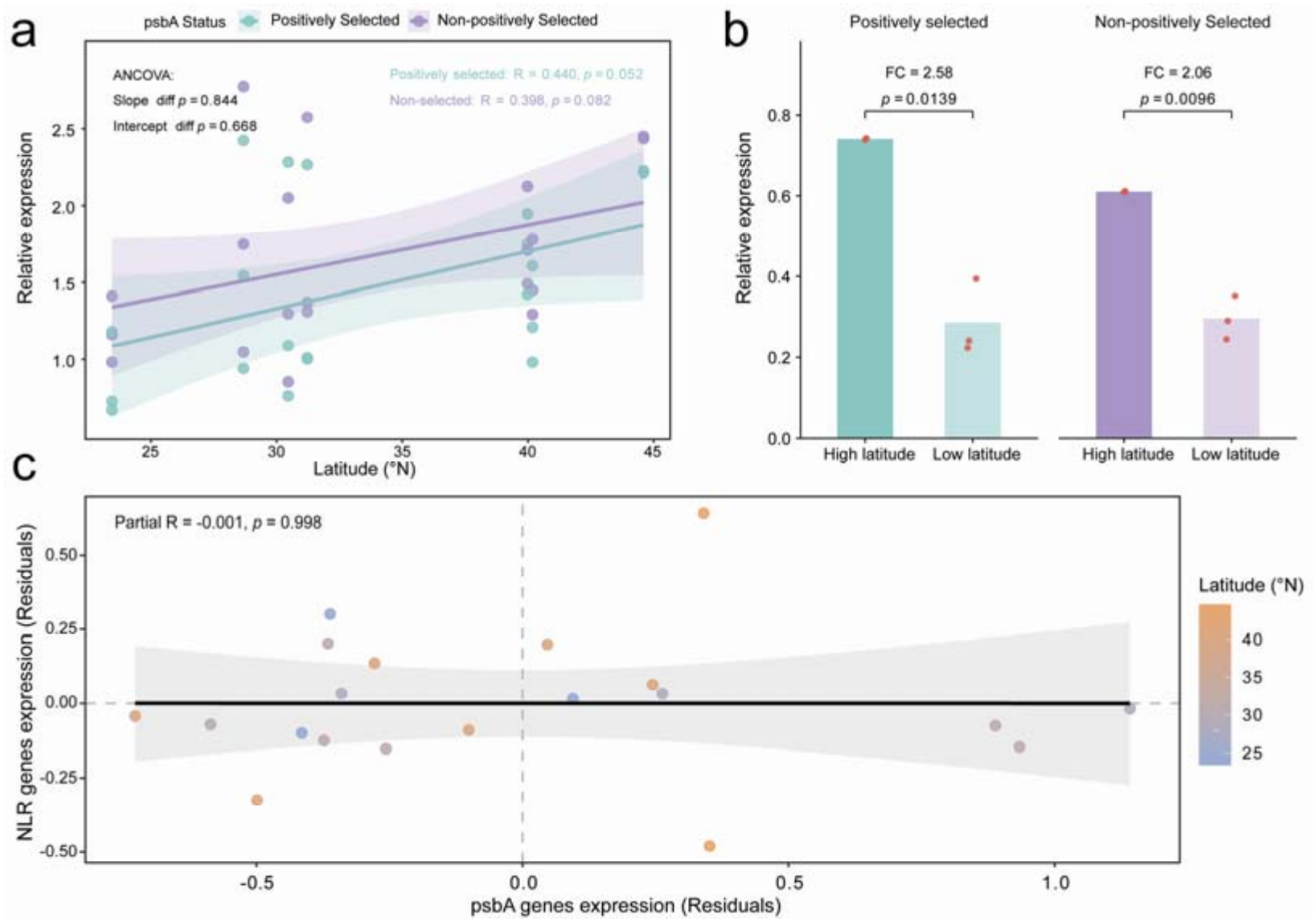
Latitudinal expression of nuclear *psbA* paralogs and its relationship with NLR expression in *Ambrosia artemisiifolia*. **(a)** Expression of positively selected (green) and non-positively selected (purple) nuclear *psbA* paralogs across the latitudinal gradient. Lines show linear fits; shading indicates 95% confidence intervals. Neither correlation reached statistical significance (positively selected: *R* = 0.440, *P* = 0.052; non-positively selected: *R* = 0.398, *P* = 0.082). ANCOVA detected no difference in slopes (*P* = 0.844) or intercepts (*P* = 0.668). **(b)** Mean expression of the two *psbA* groups in high- and low-latitude populations, with individual samples shown as points. Expression was higher in the high-latitude population (fold change = 2.58 and 2.06, respectively; Welch’s *t*-test, *P* = 0.0139 and 0.0096). **(c)** Relationship between positively selected *psbA* and total NLR expression after removing their linear associations with latitude. Point color indicates latitude; the line and shading show the linear fit and its 95% confidence interval. The partial correlation was near zero (*R* = −0.001, *P* = 0.998). Expression normalization and statistical procedures are described in Supplementary Note 4.

Comparisons between the highest- and lowest-latitude populations revealed significantly higher expression of both the positively selected copies (fold change [FC] = 2.58, *P* = 0.0139) and those without detected signatures of positive selection (FC = 2.06, *P* = 0.0096; Welch’s *t*-test; *n* = 2 and 3) in the high-latitude population (Fig. 5b). Moreover, analysis of covariance (ANCOVA) revealed no significant differences in either slopes (slope difference P = 0.844) or intercepts (*P* = 0.668) between the two groups (Fig. 5a). These results indicated broadly similar patterns of geographic expression variation among nuclear *psbA* copies, irrespective of their detected signatures of positive selection.

After accounting for latitude, we detected no significant correlation between expression of the nuclear *psbA* copies with signatures of positive selection and total NLR expression (partial r = −0.001, P = 0.998; Fig. 5c).

Collectively, these results revealed transcriptional activity and geographic variation in the expression of nuclear *psbA* copies in A. artemisiifolia. No significant negative association was detected between the expression levels of nuclear *psbA* copies and NLR genes across the sampled invasive populations.

## Discussion

By integrating multispecies comparative genomics with population-level transcriptomic analyses, our study identified recurrent patterns of gene-family turnover associated with the growth–defense axis in invasive Asteraceae. Despite substantial lineage-specific variation, the sampled invasive species shared expansions of gene families associated with photosynthesis, metabolism, and environmental signaling, alongside contractions of several defense-associated families. These shared functional patterns were associated with different gene duplication modes, suggesting that similar genomic outcomes can arise through distinct evolutionary routes. In *A. artemisiifolia,* the expression of multiple nuclear psbA copies suggests transcriptional diversification. Collectively, our findings highlight recurrent genomic features associated with plant invasiveness while revealing the complexity of their evolutionary origins and transcriptional manifestations.

### Convergent genomic evolution along the growth-defense axis

Understanding how independently invasive lineages acquire similar ecological strategies is a central challenge in invasion biology. Previous studies have demonstrated that plants can modulate their investment in growth and defense through diverse mechanisms. For instance, plants may employ a “cheaper first” sequential induction strategy to mitigate the metabolic costs of defense (Wan et al., 2025), whereas introduced populations of *Ageratina adenophora* allocate more nitrogen toward photosynthesis rather than defense (Feng et al., 2009). Although these studies provide evidence for shifts in resource allocation at physiological and phenotypic levels, whether similar ecological strategies are associated with recurrent changes in genomic features remains less well understood. Gene-family expansion and contraction represent important sources of genomic diversification during plant evolution and may contribute to adaptation to heterogeneous environments (Chen et al., 2024; Hernandez et al., 2025; Wang et al., 2023).

In our study, clustering based on gene-family expansion profiles separated the five invasive species from their comparison species, whereas contraction profiles revealed a broadly similar pattern with one exception. Despite the phylogenetic divergence among these invasive lineages, recurrent expansions were associated with photosynthesis, secondary metabolism, and signal transduction, while recurrent contractions included gene families associated with defense and stress responses such as β-1,3-glucanases and AP2/ERF family transcription factors. Furthermore, four of the five invasive species possessed smaller nucleotide-binding leucine-rich repeat (NLR) repertoires than their comparison species. These observations are consistent with previous findings of a negative association between NLR gene copy number and plant growth capacity across diverse taxa (Giolai and Laine, 2024). Together, these patterns suggest that the growth–defense axis may represent a recurrent dimension of genomic differentiation among invasive Asteraceae lineages.

The Evolution of Increased Competitive Ability (EICA) hypothesis proposes that release from specialized natural enemies favors evolutionary shifts in resource allocation from defense toward growth and reproduction (Blossey and Notzold, 1995). Although originally formulated to explain post-introduction adaptation within species, EICA provides a conceptual framework for interpreting the contrasting genomic patterns observed here. The recurrent expansion of photosynthesis-associated families and contraction of several defense-associated families are broadly consistent with the directional expectations of EICA. However, differences in gene-family size do not necessarily translate into differences in physiological resource allocation, and the evolutionary timescales represented by our interspecific comparisons extend well beyond those of recent biological invasions. Consequently, these genomic patterns should not be interpreted as direct evidence of post-introduction adaptation or enemy release. Rather, they raise the possibility that genomic features established during earlier evolutionary processes may influence the ecological strategies available to particular lineages upon introduction into novel environments.

Alternative evolutionary processes may also contribute to these shared patterns. Differences in lineage-specific selection, demographic history, ecological specialization, and genome duplication can influence gene-family evolution independently of invasion status. In particular, the extensive expansions associated with ancestral whole-genome duplication and triplication events in Asteraceae highlight the importance of genomic history in shaping contemporary functional repertoires. Thus, the recurrent patterns identified here are compatible with multiple evolutionary explanations rather than a single universal mechanism of invasion success.

### Nuclear localization and potential functional significance

As a specific example of genomic variation in a photosynthesis-related gene, we investigated the *psbA* gene, which encodes the D1 protein of Photosystem II (PSII). The widespread occurrence of nuclear *psbA* homologs across Asteraceae suggests a complex evolutionary history potentially involving plastid-to-nucleus transfer, subsequent gene duplication, or both. Previous research has shown that transgenic expression of nuclear-encoded D1 protein significantly enhanced plant growth (Chen et al., 2020), suggesting that nuclear *psbA* homologs may have functional significance. In *A. artemisiifolia*, interspecific sequence comparisons identified signatures of positive selection in four nuclear *psbA* copies, three of which were transcriptionally active in the sampled Chinese populations. Nuclear *psbA* copies with and without detected signatures of positive selection showed significantly higher expression in the high-latitude than in the low-latitude population. These observations indicate sequence-level divergence and geographic differences in transcription, although the contribution to photosynthetic function remains to be established.

The potential roles of nuclear *psbA* homologs can also be considered in relation to PSII assembly and repair. *psb27* is involved in PSII assembly and recovery from photodamage (Inagaki, 2022; Johnson et al., 2022; Roose et al., 2007; Wei et al., 2010). In *A. artemisiifolia*, *psb27* expression was significantly higher in the sampled invasive populations (Supplementary Fig. 15). This observation raises the possibility that transcriptional variation in nuclear-encoded *psbA* homologs occurs alongside changes in genes associated with PSII maintenance. Nevertheless, the functional competence of nuclear *psbA* homologs and their potential relationships with PSII assembly factors remain to be determined.

Together, these findings identify nuclear psbA homologs as an intriguing component of photosynthesis-related genomic variation in *A. artemisiifolia*. Their sequence evolution and transcriptional activity provide a basis for future studies examining whether nuclear-encoded D1 contributes to photosynthetic performance or responses to environmental conditions.

### Transcriptional variation of photosynthesis- and defense-associated genes

Beyond changes in gene-family size, transcriptional variation represents another dimension of genomic functional diversity. In *A. artemisiifolia*, seven nuclear *psbA* copies were transcriptionally detected, and both copies with and without signatures of positive selection exhibited higher expression in the highest-latitude population than in the lowest-latitude population. Although neither group exhibited a statistically significant linear relationship between expression and latitude, these differences reveal geographic variation in the expression of nuclear *psbA* copies. Whether such variation contributes to photosynthetic performance and local adaptation remains to be established.

Given the contrasting patterns of gene-family turnover along the growth–defense axis across invasive Asteraceae lineages, the expression relationship between nuclear *psbA* copies and NLR genes provides a complementary perspective. After accounting for latitude, no significant association was detected between the expression levels of these two gene sets. This finding suggests that variation in nuclear *psbA* expression is not necessarily accompanied by corresponding changes in NLR expression. However, this observation is specific to the two focal gene sets and does not exclude growth–defense trade-offs involving other genes or physiological processes.

Previous common-garden studies of *A. artemisiifolia* have similarly revealed range- and trait-specific shifts in chemical and physical defenses rather than a general reduction in defense accompanying increased growth (van Boheemen et al., 2019). Together, these observations highlight the complexity of growth–defense relationships and emphasize the importance of distinguishing genomic functional repertoires from transcriptional and physiological responses.

### Limitations of the study

Several limitations should be considered when interpreting our findings. First, differences in genome assembly and annotation quality, together with lineage-specific duplication histories, may influence gene-family size estimates. Second, the limited number of invasive lineages and their comparison species constrains the extent to which the observed patterns can be generalized across Asteraceae. Third, gene copy number and transcript abundance do not necessarily reflect protein abundance or physiological function. Broader phylogenetic sampling, population-level genomic comparisons, and experimental validation will be important for determining whether the identified genomic features contribute directly to invasion success.

## Materials and methods

### Plant materials, DNA sequencing, and RNA sequencing

We collected seeds in 2018 from a wild population of *Ambrosia artemisiifolia* in Mudanjiang, Heilongjiang Province, China (44.6° N, 129.7° E), and grew plants from those seeds at the Botanical Garden of Beijing Normal University in 2021. We harvested fresh leaves from one plant and flash-froze them in liquid nitrogen for DNA extraction. Genomic DNA was sequenced on the PacBio Revio platform. Details of DNA extraction, library preparation, and HiFi and Hi-C sequencing are provided in Supplementary Notes 1 and 2.

We harvested roots, stems, leaves, and flowers from the same individual, immediately flash-froze them in liquid nitrogen, and extracted total RNA using the TIANGEN RNAprep Pure Plant Plus Kit. Libraries were sequenced on an Illumina NovaSeq platform to obtain 2 × 150 bp paired-end reads for genome annotation (Supplementary Note 3 and Supplementary Table 6).

### Genome assembly and assessment

PacBio subreads were processed with SMRT Link v9.0 (--min-passes=3, --min-rq=0.99) to obtain high-fidelity (HiFi) circular consensus reads (Supplementary Note 1). We assembled the 52× HiFi dataset with Hifiasm v0.19.5 (Cheng et al., 2021) and used the primary contigs for scaffolding. Hi-C libraries were sequenced on the DNBSEQ-T7 platform to generate 2 × 150 bp paired-end short reads (102× coverage; Supplementary Note 2). We aligned the Hi-C reads to the primary contigs using HiCUP v0.7.3 (Wingett et al., 2015) and retained valid interaction pairs. We used ALLHiC v0.9.8 (Zhang et al., 2018; Zhang et al., 2019) to cluster, order, and orient the contigs, then manually curated the scaffolds using the Hi-C contact maps in Juicebox v1.11.08 (Durand et al., 2016).

We used Illumina paired-end reads (100× coverage) to estimate genome size and aligned them to the final assembly using BWA v0.7.17 (Li, 2013) to assess mapping rate, coverage, and depth. HiFi reads were also mapped to the assembly. We evaluated completeness using BUSCO v5.1.2 (Simao et al., 2015) with the embryophyta_odb10 database, assessed assembly accuracy using Inspector v1.0.1 (Chen et al., 2021), and calculated the LTR Assembly Index (LAI) (Ou et al., 2018) using LTR_retriever v2.9.0 (Ou and Jiang, 2018).

We assembled the *A. artemisiifolia* chloroplast genome using GetOrganelle v1.7.7.0 (Jin et al., 2020) and annotated it using PGA v1.0 (Qu et al., 2019).

### Genome annotation

We masked repetitive sequences before gene annotation. We constructed a *de novo* repeat library using LTR_FINDER v1.07 (Xu and Wang, 2007), RepeatScout v1.05 (Price et al., 2005), RepeatModeler v1.08 (https://github.com/Dfam-consortium/RepeatModeler), and TRF v4.09 (Benson, 1999). We used RepeatMasker v4.05 (Smit et al., 2013) with the *de novo* and Repbase libraries (Bao et al., 2015) to annotate repetitive sequences in the *A. artemisiifolia* genome.

We combined three sources of evidence for gene prediction. For *de novo* predictions, we used AUGUSTUS v3.2.3 (Stanke and Waack, 2003), GlimmerHMM v3.0.4 (Majoros et al., 2004), GeneID v1.4.5 (Blanco et al., 2007), and GENSCAN v1.0 (Burge and Karlin, 1997). For homology-based predictions, we aligned proteins to the genome using BLAST v2.2.26 (Camacho et al., 2009) and inferred gene structures using GeneWise v2.4.1 (Birney et al., 2004). The proteins came from *Arabidopsis thaliana*, *Erigeron canadensis*, *Artemisia annua*, *Lactuca saligna*, *Helianthus annuus*, and *Mikania micrantha*. For transcript-based predictions, we aligned RNA-seq reads to the assembled genome using HISAT2 v2.2.1 (Kim et al., 2019), assembled transcripts with Cufflinks v2.1.1 (Trapnell et al., 2012), and inferred gene structures from transcript alignments using PASA v2.4.1 (Haas et al., 2003).

We integrated the *de novo*, homology-based, and transcript-based predictions into a nonredundant gene set using EVidenceModeler v1.1.1 (Haas et al., 2008). We then refined the gene models with PASA v2.4.1 (Haas et al., 2003) to incorporate untranslated regions and alternative splice isoforms.

We assessed transcript support for the retained gene models and assigned functional annotations using NR, Swiss-Prot (Bairoch and Apweiler, 2000), KEGG (http://www.genome.jp/kegg/), and InterPro (Zdobnov and Apweiler, 2001). InterPro annotations included Pfam domains and GO terms (Supplementary Table 9).

### Gene family and phylogenomic analysis

A total of 16 Asteraceae species and two outgroup species (*Vitis vinifera* and *Coffea canephora*) were included in the comparative analyses (Supplementary Table 1). We included all publicly available chromosome-level genome assemblies of Asteraceae species with BUSCO completeness scores above 90% (database: eudicots_odb10) at the start of the study (2025.9). The resulting dataset included five invasive species. The five focal invasive Asteraceae species, *A. artemisiifolia*, *Centaurea solstitialis*, *E. canadensis, L. saligna,* and M. micrantha, were selected based on their invasion status as described in the original genome publications and the availability of genomic resources at the time of data collection. These five species represent distinct phylogenetic lineages within Asteraceae. For each invasive species, the closest phylogenetic relative among the species with reference genomes in the dataset was selected as a comparison species. The corresponding comparison species were *Helianthus annuus, Arctium lappa, Chrysanthemum indicum, Lactuca sativa, and Stevia rebaudiana, respectively.* The remaining six Asteraceae species were included to provide a broader phylogenetic context for gene-family evolution. All reference assemblies used in the comparative analysis were chromosome-level assemblies.

We retained the protein sequence from the longest transcript of each protein-coding gene and inferred gene families with OrthoFinder v3.0.1b1 (Emms and Kelly, 2019) using default parameters.

We inferred the species phylogeny from OrthoFinder single-copy orthologs using IQ-TREE v3.0.1 (Wong et al., 2025) and estimated divergence times using MCMCTree (Yang, 2007). We calibrated the divergence between *H. annuus* and *V. vinifera* at 111.4–123.9 million years ago based on TimeTree (www.timetree.org).

We assessed gene-family expansion and contraction on the dated phylogeny using CAFE 5 v5.0 (Mendes et al., 2020). We retained families present in at least one ingroup and one outgroup species and containing no more than 100 genes in any species. Expansions and contractions with P < 0.05 were treated as significant. We used custom scripts to compare expanded families among species and to identify families that expanded or contracted in multiple invasive lineages. To assess WGD and WGT events, we used WGDi v0.6.1 (Sun et al., 2022) and examined collinearity and synonymous substitutions per synonymous site (Ks). We compared Ks distributions for collinear paralogs within *A. artemisiifolia*, *M. micrantha*, *E. canadensis*, *C. solstitialis*, and *L. saligna*, and for orthologs in two contrasts: *A. artemisiifolia* with *H. annuus* and with *E. canadensis*.

We classified duplicates using DupGen_finder v1.11 (Qiao et al., 2019) with default parameters. The categories were whole-genome duplication (WGD), tandem duplication (TD), proximal duplication (PD), transposed duplication (TSD), and dispersed duplication (DSD). We compared the distribution of Ks values across duplication modes and tested for GO enrichment among the genes assigned to each mode.

### Validation using third-generation sequencing data

To assess long-read support for each of the ten nuclear *psbA* loci, we recorded read coverage in 5 kb windows stepped every 1 kb across the interval spanning the upstream and downstream neighboring genes.

### PCR validation

For PCR validation, we extracted genomic DNA from leaves of a second individual collected at the same sampling site in Mudanjiang, Heilongjiang Province, as the individual used for reference assembly. We used the TIANGEN Plant Genomic DNA Extraction Kit (Cat. No. DP321), assessed DNA quality and concentration using a NanoDrop 2000 spectrophotometer (Thermo Fisher Scientific, USA), and checked DNA integrity on a 1% agarose gel.

PCR amplification was performed using the 2×EasyTaq PCR SuperMix (+dye) kit (Cat. No. AS111-12, TransGen Biotech, China). The reaction mixture (25 µL) consisted of 12.5 µL of 2×EasyTaq PCR SuperMix, 1 µL of each primer (10 µM), 1 µL of template DNA (50–100 ng), and nuclease-free water to adjust the final volume. The PCR conditions were as follows: initial denaturation at 94°C for 5 min; 35 cycles of denaturation at 94°C for 30 s, annealing at 55°C for 30 s, and extension at 72°C for 1 min; and a final extension at 72°C for 10 min. The primers used for amplification are listed in Supplementary Table 2.

We separated PCR products by electrophoresis on a 1% agarose gel in 1× TAE buffer at 100 V for 30 min. We stained the gel with GoldView and visualized the bands under UV light. Amplicon sizes were compared with a Trans2K DNA marker (TransGen Biotech, China) to check for bands of the expected size.

### Phylogenetic inference based on *psbA* genes from chloroplast and nuclear genomes

We extracted chloroplast-encoded *psbA* sequences and their nuclear homologs from the 18 species and aligned them using MAFFT v7.525 (Katoh and Standley, 2013) with default parameters. We trimmed low-quality or ambiguously aligned regions using trimAl v1.5.rev1 (Capella-Gutiérrez et al., 2009) with the -automated1 option. We inferred a maximum-likelihood tree using IQ-TREE v3.0.1 (Wong et al., 2025) with ModelFinder (-m MFP), 1,000 ultrafast bootstrap replicates (-B 1000), nearest-neighbor interchange optimization (-bnni), and 1,000 SH-like approximate likelihood ratio test replicates (-alrt 1000). We reconciled the gene tree with the species tree using GeneRax v2.0.4 (Morel et al., 2020) and visualized and annotated it in FigTree (https://tree.bio.ed.ac.uk/software/figtree/).

### Positive selection analysis

We tested for signatures of positive selection in ragweed nuclear *psbA* homologs using codeml in PAML (Yang, 2007). For the branch analysis, we compared a one-ratio model (model = 0, NSsites = 0) with a model allowing a separate ratio for the focal foreground branch (model = 2, NSsites = 0). For the branch-site analysis (model = 2, NSsites = 2), the null model fixed the foreground ω at 1 (fix_omega = 1, omega = 1), and the alternative model estimated it from a starting value of 1.1 (fix_omega = 0, omega = 1.1). We mapped candidate sites inferred under the branch-site model onto AlphaFold-predicted protein structures (Abramson et al., 2024) (Supplementary Fig. 14).

### Annotation of NLR genes

We identified candidate nucleotide-binding leucine-rich repeat (NLR) loci using NLR-Annotator v2.1b (Steuernagel et al., 2020). We retained annotated gene models as putative NLR genes if they overlapped a predicted NLR locus by more than 50% and contained an NB-ARC domain.

### Whole-genome comparison of *A. artemisiifolia* from China and North America

We aligned the North American *A. artemisiifolia* reference assembly (Laforest et al., 2024) to the Chinese reference assembly using MUMmer v4.0.0 (Marcais et al., 2018) with -l 40 -g 90 -b 100 -c 200. We used SyRI v1.3 (Goel et al., 2019) to identify structural and local sequence differences between the assemblies. We compared the positions of nuclear *psbA* loci in aligned or rearranged regions and used GeMoMa v1.9 (Keilwagen et al., 2016) to predict candidate counterparts in the North American assembly for the two Chinese loci without a corresponding region in the whole-genome comparison.

### Transcriptomic analysis

We reanalyzed published common-garden RNA-seq data from seven Chinese *A. artemisiifolia* populations (NCBI BioProject PRJNA1080606) (Yang et al., 2024). To reduce developmental-stage variation, we used only July samples (Supplementary Table 3). Reads were filtered with Trimmomatic v0.39 and aligned to the reference genome with STAR v2.7.11a. One sample with a 68% alignment rate was excluded. The remaining 20 individuals had alignment rates above 80%. We quantified transcript abundance with Salmon v1.10.2 (Patro et al., 2017) using a decoy-aware index built from the reference genome and coding sequences, retaining duplicate transcripts and enabling sequence-specific and GC bias correction. We retained target loci with TPM ≥ 1 in at least two individuals from at least one population. For each individual, we summed TPM within each focal gene set, divided by the geometric mean TPM of 500 reference genes selected for stable expression, and log-transformed the ratio as log (ΣTPM/Gs + 1). Reference genes had a mean TPM of at least 10 and were ranked by their coefficient of variation (Supplementary Note 4).

### GO enrichment analysis and statistical tests

We performed Gene Ontology biological process enrichment analyses in R using clusterProfiler v4.12.0 (Wu et al., 2021; Yu et al., 2012). We considered terms significant at a Benjamini–Hochberg-adjusted P < 0.05.

We compared expanded-to-contracted family ratios for the five invasive species and their five near relatives using simulation-based phylogenetic ANOVA (phylANOVA in phytools (Revell, 2012)) and applied the Benjamini–Hochberg adjustment. For the transcriptomic analyses, we grouped nuclear *psbA* copies by whether a signature of positive selection was detected. We used analysis of covariance (ANCOVA) to compare the latitude–expression slopes and intercepts of the two groups. We used Welch’s t-tests to compare the highest- and lowest-latitude populations. To test the association between expression of the nuclear *psbA* copies with signatures of positive selection and total NLR expression, we regressed each expression measure against latitude and correlated the residuals across individuals (Supplementary Note 4).

## Conclusions

This study presents a high-quality chromosome-scale genome for *A. artemisiifolia* and establishes a multi-species comparative framework to investigate the genomic architectures associated with plant invasions. Our findings reveal recurrent patterns of gene-family turnover along the growth–defense axis across invasive Asteraceae lineages, characterized by expansions of growth-associated gene families and contractions of several defense-associated repertoires. Despite these recurrent patterns of gene-family evolution, the underlying duplication modes varied among invasive species, suggesting that similar genomic outcomes may arise through distinct evolutionary routes. In *A. artemisiifolia*, nuclear *psbA* copies exhibited signatures of positive selection and geographic variation in expression, with no significant negative association between nuclear *psbA* and NLR expression across the sampled invasive populations. Collectively, these findings provide a genomic perspective on evolutionary convergence along the growth–defense axis and establish a foundation for understanding the functional and evolutionary significance of gene-family turnover in plant invasions.

## Data availability

The raw genomic and transcriptomic sequencing data, as well as the assembled genome sequences and annotation files generated in this study, have been deposited at NCBI (BioProject accession: PRJNA1235133). These data are also accessible via the following web link: https://cmb.bnu.edu.cn/Ambrosia_artemisiifolia/index.php.

## Code availability

All source code and custom scripts used in this study are available at GitHub (https://github.com/CMB-BNU/AsteraceaeGenome).

## Acknowledgments

This work was supported by the National Natural Science Foundation of China (32471594 and 32371582).

## Author contributions

E.P. and Y.M. conceived and designed the study. Y.C., X.L., B.Z. and W.L. prepared the biological samples for sequencing. E.P. and Y.M. developed the computational framework. Y.M. performed the genomic data analyses. H.W. conducted the transcriptomic analyses. J.L. predicted the structure of proteins. Q.Z., Y.M. and N.Z. developed the database, and H.S. performed the experimental PCR validations. E.P., Y.M., W.L. and Z.L. wrote the manuscript. All the authors have read and approved the final version of the manuscript.

## Competing interests

The authors declare no competing interests.

## Ethics declaration

Not applicable.

## Additional information

**Data set** is available for this paper at https://cmb.bnu.edu.cn/Ambrosia_artemisiifolia/index.php.

## Supplementary information

The online version contains supplementary material.

## Notes

https://cmb.bnu.edu.cn/Ambrosia_artemisiifolia/index.php

### Competing Interest Statement

The authors have declared no competing interest.

