## Supplementary information for "Convergent gene-family turnover along the growth-defense axis in invasive Asteraceae"

**This Supplementary Data file includes:**

Supplementary Notes 1-4, which contain additional information on the methodology and results.

Supplementary Figs. 1-15.

Supplementary Tables 1-11.

**Supplementary Note**

**Supplementary Note 1**

**PacBio HiFi sequencing.** The genome of *A. artemisiifolia* was sequenced on the PacBio Revio platform (Pacific Biosciences, CA, USA). High-quality genomic DNA was isolated from fresh leaves of *A. artemisiifolia* cultivated at the Botanical Garden of Beijing Normal University, Beijing, China. Fresh leaves were frozen in liquid nitrogen, and genomic DNA was extracted using the DNAquick Plant System (TIANGEN Biotech, Beijing, China). Quality was assessed with NanoDrop One spectrophotometer and a Qubit 3.0 Fluorometer (Thermo Fisher Scientific, MA, USA), with respect to purity (A260/A280 and A260/A230 ratios) and concentration.

Following quality assessment, high-quality genomic DNA was sheared using a g-TUBE device (Covaris, Woburn, MA, USA), and large fragments (≥15 kb) were enriched and purified using AMPure PB magnetic beads (PacBio, 100-265-900). PacBio SMRTbell libraries were prepared using the SMRTbell Prep Kit 3.0 according to the manufacturer's protocol (Pacific Biosciences, CA, USA). The library fragment size was analyzed using the Agilent 2100 Bioanalyzer (Agilent Technologies, USA), while the library concentration was measured with the Qubit 4.0 (Life Technologies, Carlsbad, CA, USA). Qualified libraries were evenly loaded onto SMRT Cell chips and sequenced on the PacBio Revio platform (Pacific Biosciences, CA, USA).

Raw subreads were processed using SMRTLink V9.0 (--min-passes=3, --min-rq=0.99) to generate circular consensus sequencing reads. HiFi reads were subsequently assembled using hifiasm (https://github.com/chhylp123/hifiasm), and the resulting primary contigs were used for downstream genome assembly and evaluation.

**Supplementary Note 2**

**High-throughput chromosome conformation capture (Hi-C) sequencing.** Chromosome conformation capture sequencing, such as Hi-C, facilitates the resolution of haplotypes during genome assembly. Standard Hi-C libraries preparation involves cross-linking, restriction enzyme digestion, biotin labeling, cyclization, purification, and subsequent sequencing.

Briefly, *A. artemisiifolia* samples were fixed with 1% formaldehyde solution and digested with HindIII restriction enzyme. After end-repair and biotinylation, interacting fragments were ligated with T4 DNA ligase. Cross-links were reversed by proteinase K digestion, and ligated DNA was purified. Finally, the purified DNA was fragmented to 300~500 bp, and biotin-labeled fragments were enriched using Dynabeads M-280 Streptavidin (Thermo Fisher Scientific, Waltham, MA, USA).

The Hi-C library was constructed and subsequently sequenced on the DNBSEQ-T7 platform (MGI, Shenzhen, China) with 2 × 150 bp paired-end reads. Clean Hi-C reads were aligned to the contig-level assembly using HICUP (v0.7.3), and valid interaction pairs were retained for downstream chromosome-level scaffolding. Contigs were clustered, ordered, and oriented into pseudochromosomes using ALLHiC (v0.9.8) based on chromatin interaction patterns. The resulting assembly was manually curated and refined using JuiceBox (v1.11.08) based on the Hi-C contact map, yielding a chromosome-level genome assembly.

**Supplementary Note 3**

**RNA Extraction, Library Preparation, and Sequencing.** The RNA-seq data were used as transcript evidence for genome annotation. To prepare RNA-seq libraries, total RNA was extracted from roots, stems, flowers, and leaves of the same individual used for genome sequencing, using the RNAprep Pure Plant Plus Kit (TIANGEN Biotech, Beijing, China) following the manufacturer's protocol.

RNA quality was assessed in terms of degradation/contamination, purity, and integrity. Specifically, RNA degradation and contamination were monitored on 1% agarose gels. RNA purity was assessed using the NanoPhotometer spectrophotometer (IMPLEN, CA, USA), and RNA integrity was assessed using the RNA Nano 6000 Assay Kit on the Bioanalyzer 2100 system (Agilent Technologies, CA, USA).

Sequencing libraries were prepared using the NEBNext Ultra RNA Library Prep Kit for Illumina (NEB, USA). mRNA was purified from total RNA using poly-T oligo-attached magnetic beads and converted to cDNA. Final libraries (~250–300 bp) were sequenced on the Illumina NovaSeq platform with 2 × 150 bp paired-end reads at Novogene (Beijing, China).

**Supplementary Note 4**

**Transcriptomic Data Source and Preprocessing.** Transcriptomic data were obtained from our previously published dataset (NCBI BioProject: PRJNA1080606; BioSample: SAMN40142471). To avoid confounding effects associated with differing developmental stages and to maintain phenological synchrony across geographic origins, only RNA-seq data from the July sampling time point were analyzed in this study.

Raw reads were trimmed and filtered using Trimmomatic v0.39. High-quality reads were then aligned to the reference genome via STAR v2.7.11a and quantified using Salmon v1.10.2. One sample was identified as a quality outlier and excluded due to an exceptionally low mapping rate (68%, compared with >80% across all remaining samples), yielding a final cohort of 20 individuals for downstream analyses.

**Transcriptome analysis.** Transcript abundance was quantified using Salmon v1.10.2. To prevent spurious mapping, a decoy-aware index was constructed by combining the A. artemisiifolia reference genome and coding sequences (CDS), retaining duplicate transcripts. Paired-end reads were mapped to this index with sequence-specific and GC bias corrections enabled. Positively selected psbA paralogs were predefined based on prior evolutionary selection analyses. To eliminate background transcriptional noise, a population-level filtering criterion was applied: target loci were retained only if they exhibited an expression level of TPM ≥ 1.0 in at least two samples within at least one geographic population.

To accurately compare the transcriptional output of nuclear-integrated psbA genes and NLR defense genes across broad geographic populations without compositional bias, a cumulative normalization strategy was implemented. A robust basal transcriptional reference was established by selecting 500 stably expressed reference genes. These reference candidates were filtered for sufficient basal expression (mean TPM ≥ 10) and ranked by their coefficient of variation. For each sample, the geometric mean of these 500 reference genes (Gs) was calculated as a sample-specific normalization factor. The TPM values for target gene categories were aggregated within each sample, normalized against Gs, and log-transformed using the formula log2(ΣTPM/Gs + 1).

All statistical analyses and visualizations were performed in R. To evaluate latitudinal regulatory trajectories, analysis of covariance (ANCOVA) was employed to test for differences in slopes and intercepts between positively and non-positively selected psbA genes. To assess the uncoupled expression without the confounding effect of geographic clines, a residual-based partial correlation analysis was conducted. The relative expression of positively selected psbA genes and total NLR genes were independently regressed against latitude. The resulting residuals, which represent net transcriptional investment, were subsequently utilized to evaluate their statistical independence.

### Supplementary Figure

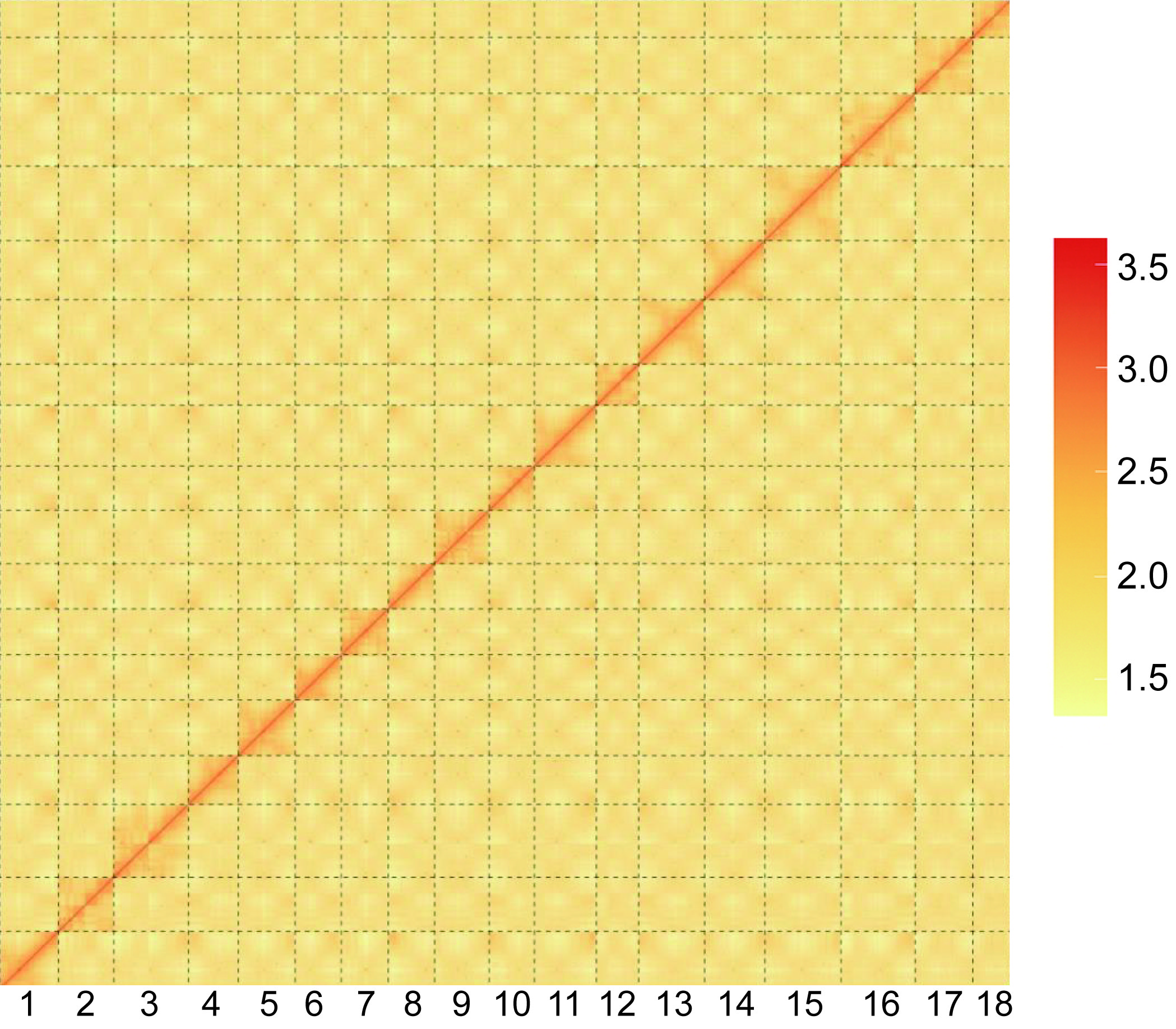

**Supplementary Fig. 1. Hi-C contact map of the assembled genome.** Genome-wide heatmap showing Hi-C contact frequencies. Strong signals are observed along the main diagonal, with square domains corresponding to individual chromosomes.

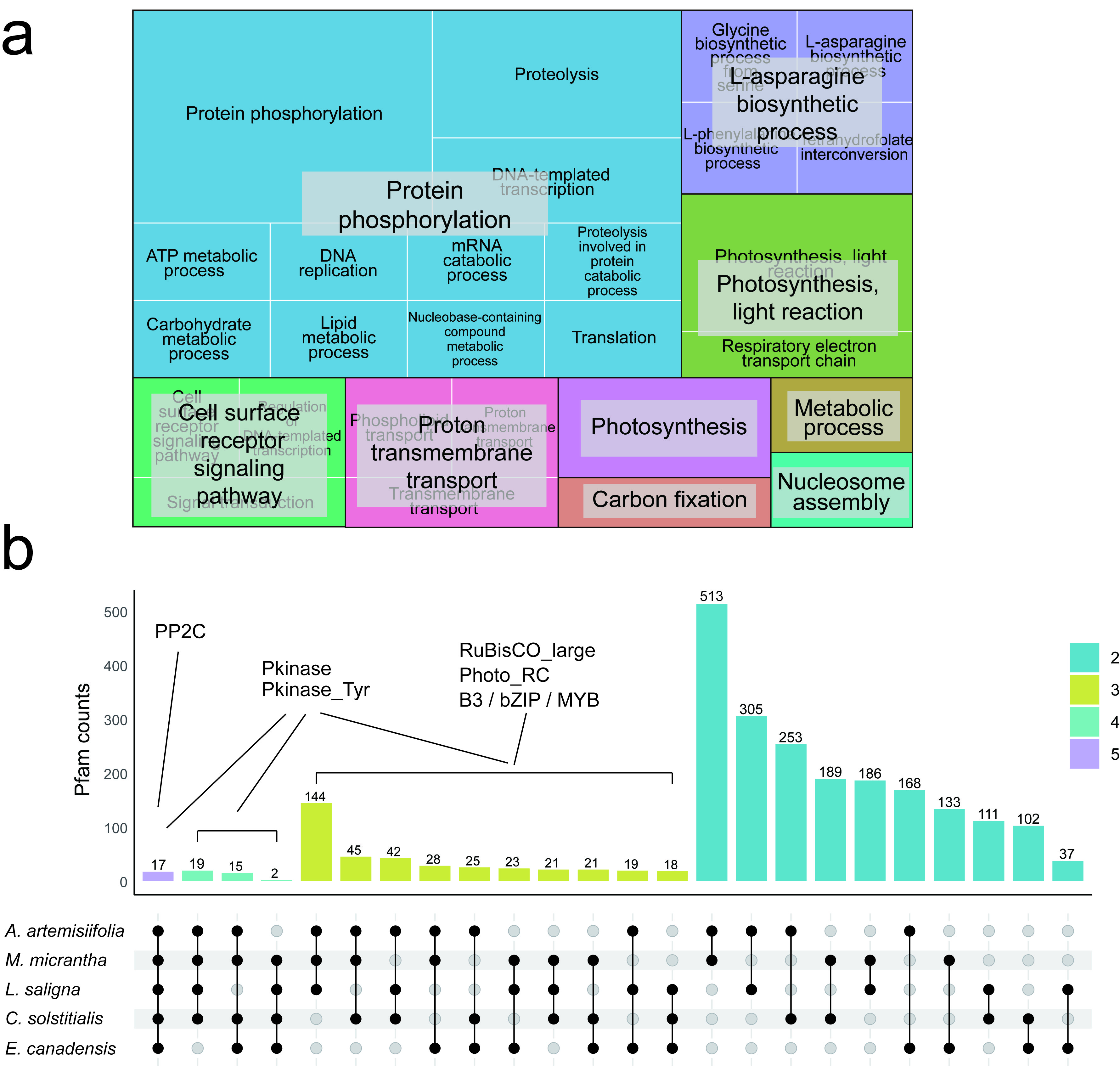

**Supplementary Fig. 2. Functional landscape of shared expanded gene families and associated Pfam domains in invasive species.** (a) Treemap of GO biological process terms for gene families expanded in A. artemisiifolia, M. micrantha, and L. saligna, which include protein phosphorylation, metabolic processes, and photosynthesis-related functions such as light reactions and carbon fixation. Block size corresponds to gene number. (b) UpSet plot showing shared expanded gene families across species and associated Pfam domains. Annotated domains include Pkinase, PP2C, RuBisCO_large, Photo_RC, and transcription factor-related domains (B3, bZIP, MYB), representing signal transduction, photosynthesis, and transcriptional regulation.

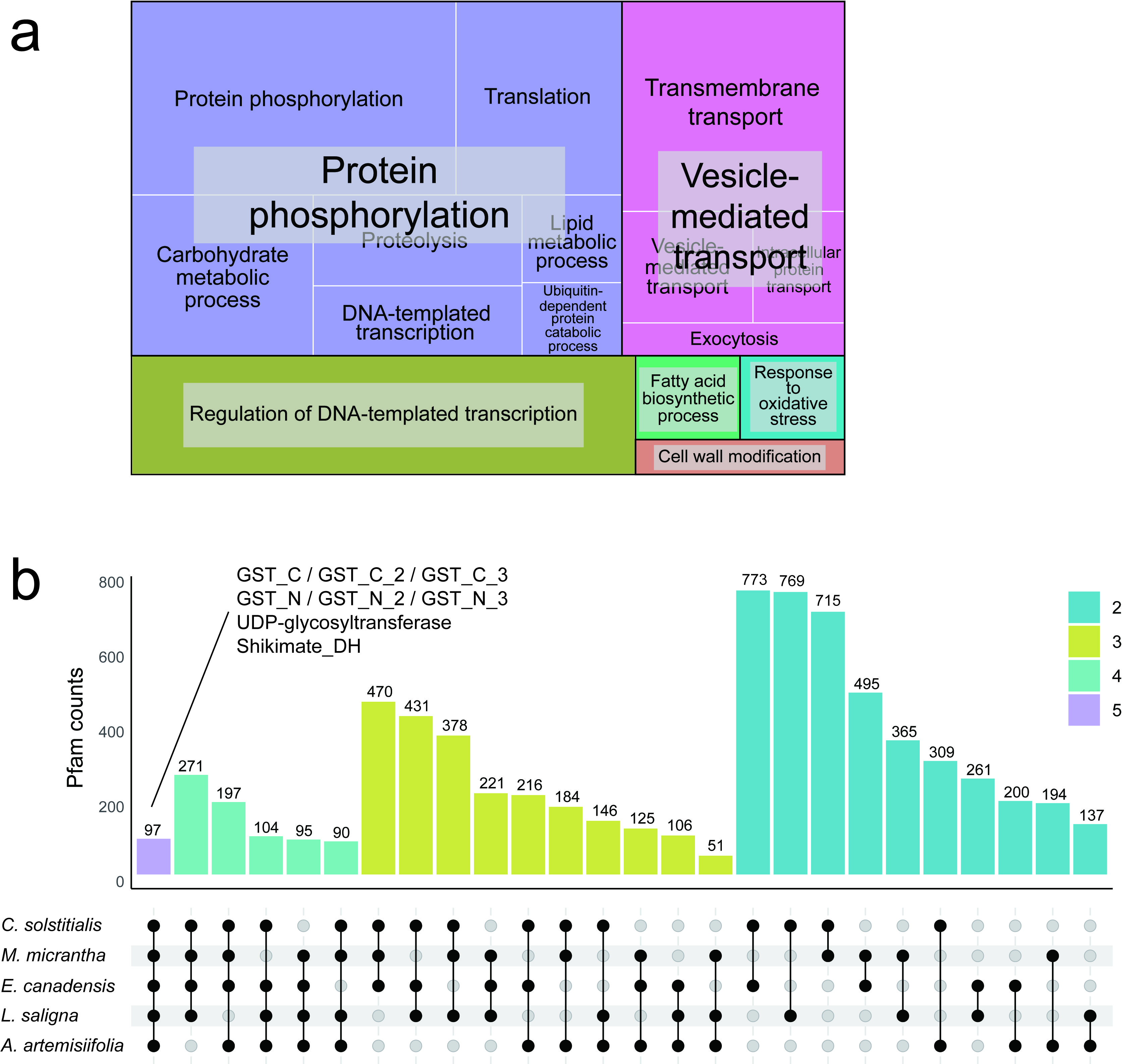

**Supplementary Fig. 3. Functional landscape of contracted gene families and associated Pfam domains in invasive species**. (a) Treemap of GO biological process terms for gene families contracted across all five species, which include protein phosphorylation, transmembrane transport, vesicle-mediated transport, and response to oxidative stress. (b) UpSet plot showing shared contracted gene families and associated Pfam domains. Annotated domains include GST families, UDP-glycosyltransferases, and shikimate pathway-related enzymes, which are involved in detoxification and stress response processes.

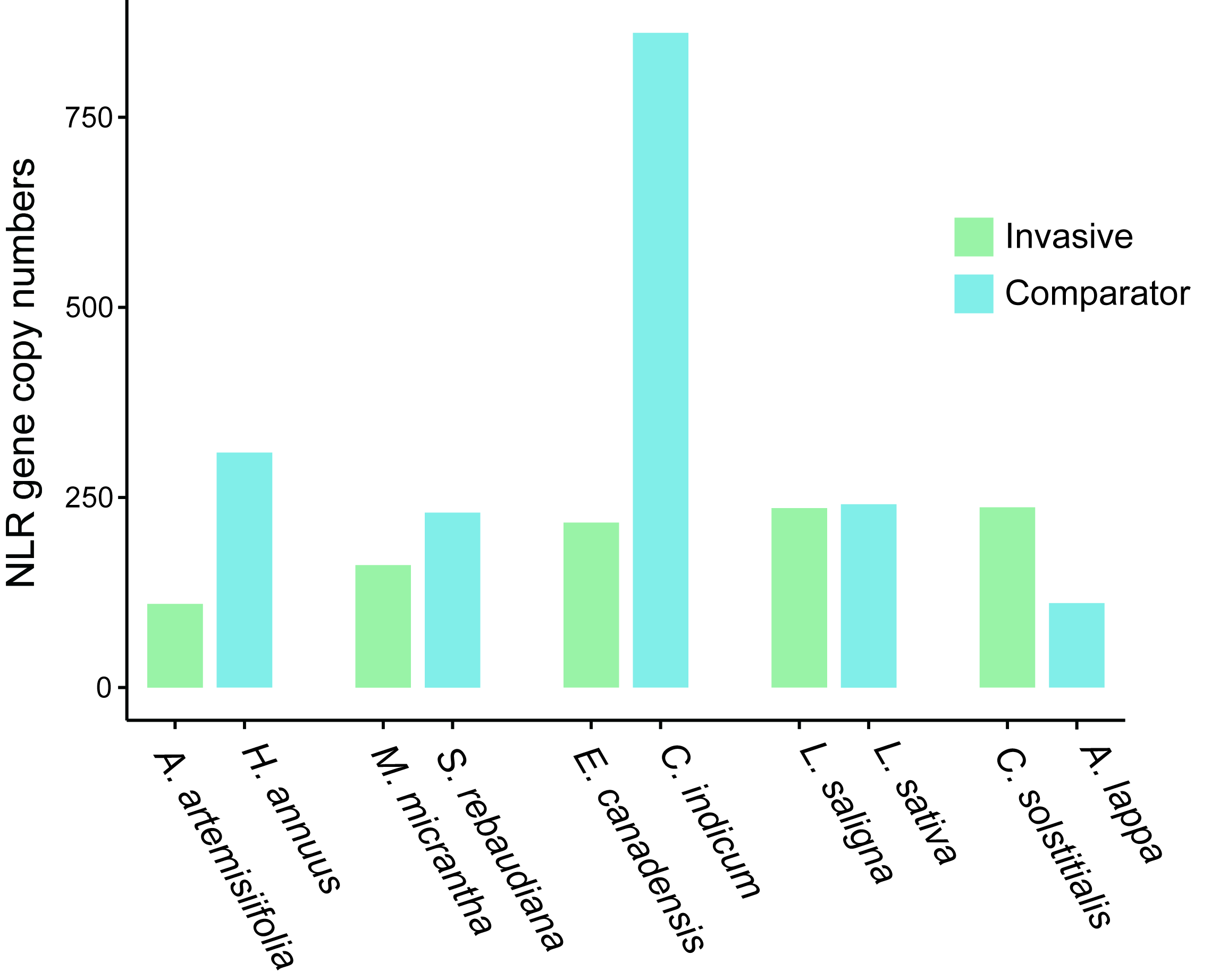

**Supplementary Fig. 4. The number of NLR-encoding genes between invasive and their closely related comparator species.** In four of the five pairwise comparisons, with the *C. solstitialis*-*A. lappa* pair being the exception, invasive species consistently possessed fewer NLR‑encoding gene copies than their comparator relatives.

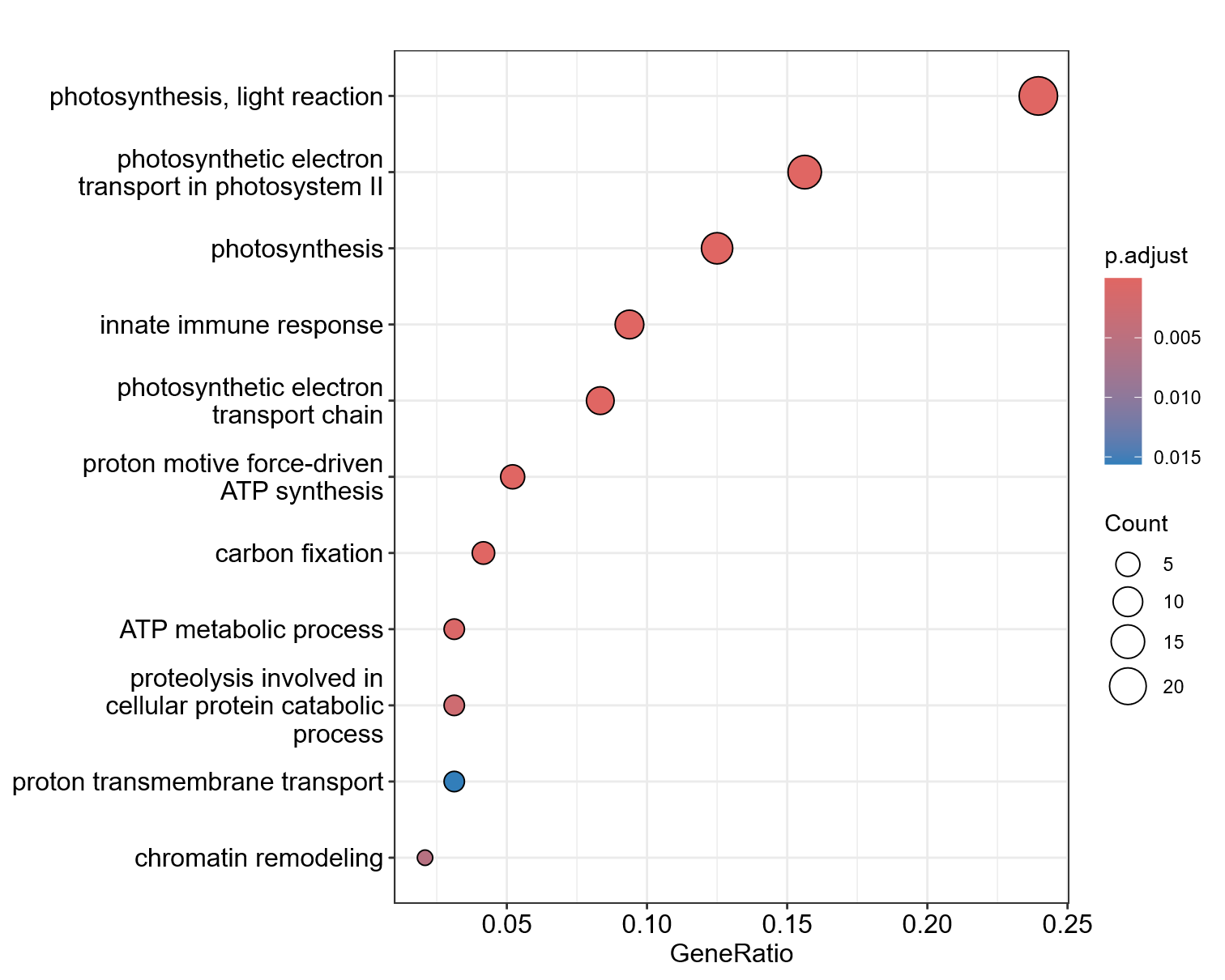

**Supplementary Fig. 5. GO enrichment analysis of biological processes for significantly expanded gene families in *A. artemisiifolia* and *M. micrantha.*** Dot plot showing enriched GO biological process terms. The x-axis represents the GeneRatio, and the y-axis lists GO terms. Dot size indicates the number of genes associated with each term, and color represents the adjusted *p*-value (p.adjust).

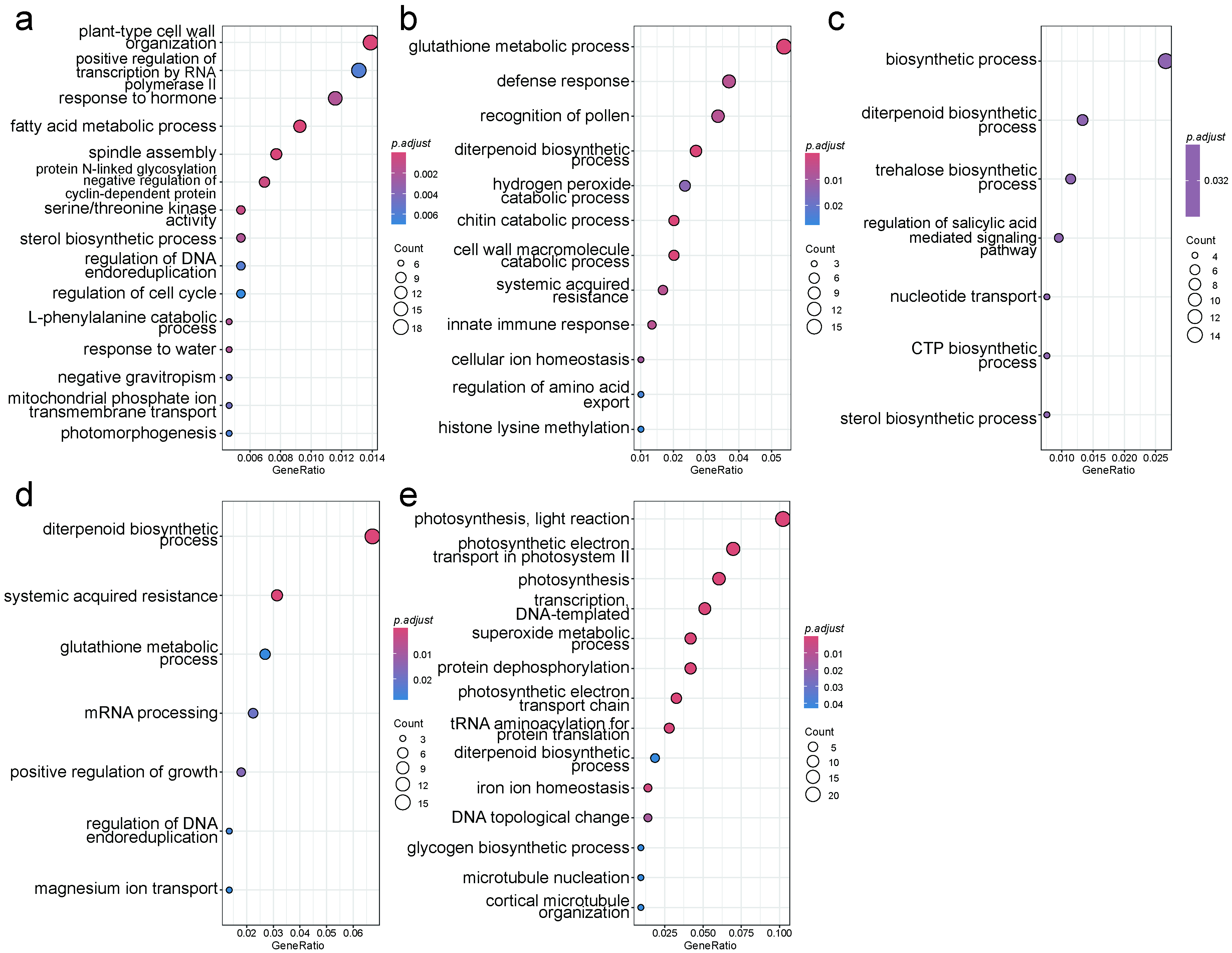

**Supplementary Fig. 6. GO enrichment of expanded gene families categorized by duplication modes**. Dot plots showing enriched GO biological process terms for expanded gene families derived from different duplication modes: (a) whole-genome duplication, (b) tandem duplication, (c) transposed duplication, (d) proximal duplication, and (e) dispersed duplication. The x-axis represents GeneRatio, dot size indicates the number of genes, and color represents the adjusted *p*-value (p.adjust). Distinct functional profiles are observed among duplication modes, with dispersed duplications enriched in photosynthesis- and metabolism-related processes, while tandem and proximal duplications show enrichment in stress response and regulatory processes.

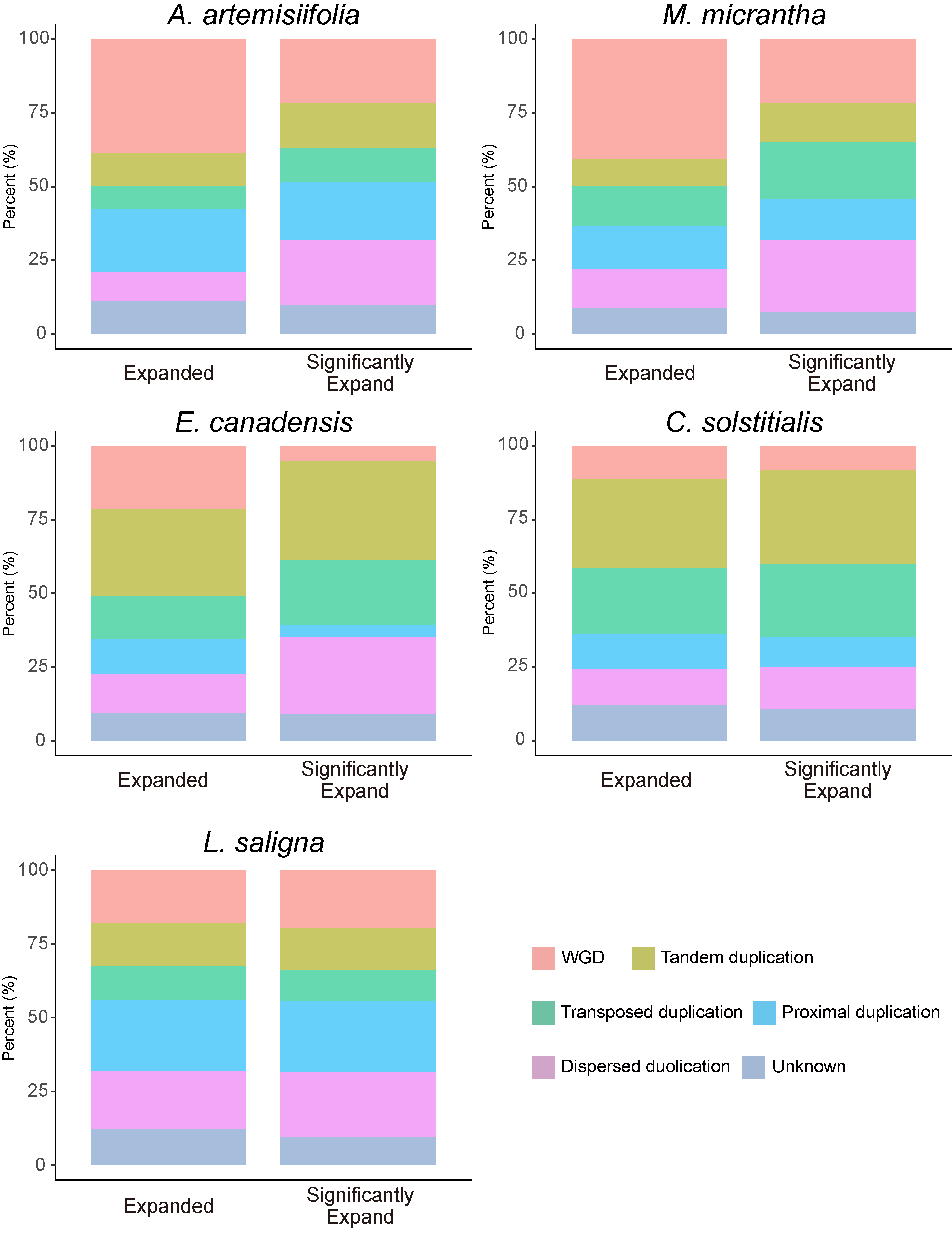

**Supplementary Fig. 7. Gene duplication-modes in expanded families from** **five invasive species.** *A. artemisiifolia* and *M. micrantha* exhibited similar patterns, with dispersed duplication (DSD)–derived genes accounting for the largest proportion among significantly expanded gene families. In contrast, tandem duplication (TD)–derived genes were predominant in significantly expanded families in *E. canadensis* and *C. solstitialis*, whereas transposed duplication (TSD)–derived genes represented the largest proportion in *L. saligna*. These results indicate that the mechanisms underlying the formation of expanded gene families differ among invasive species.

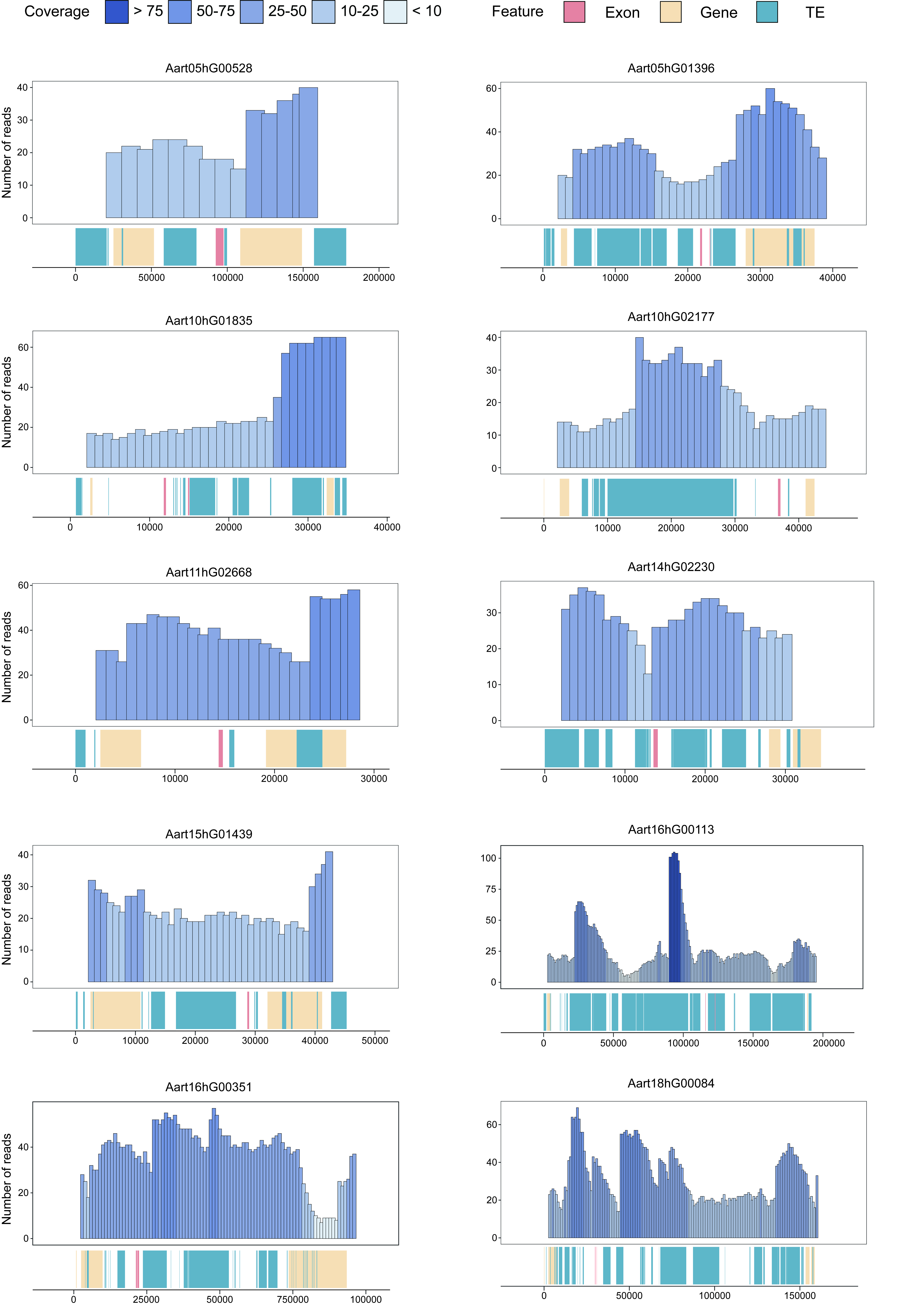

**Supplementary Fig. 8. Genomic locations and long-read sequencing coverage of ten *psbA* genes.** The figure illustrates the genomic positions and long-read sequencing coverage of ten *psbA* genes, highlighting their relative spatial relationships with flanking TEs and neighboring genes.

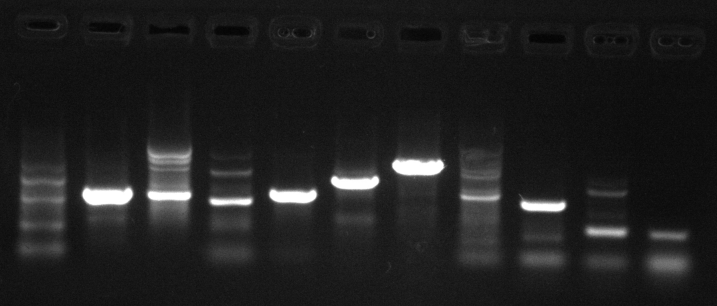

**Supplementary Fig. 9. Original, uncropped images of PCR gels.**

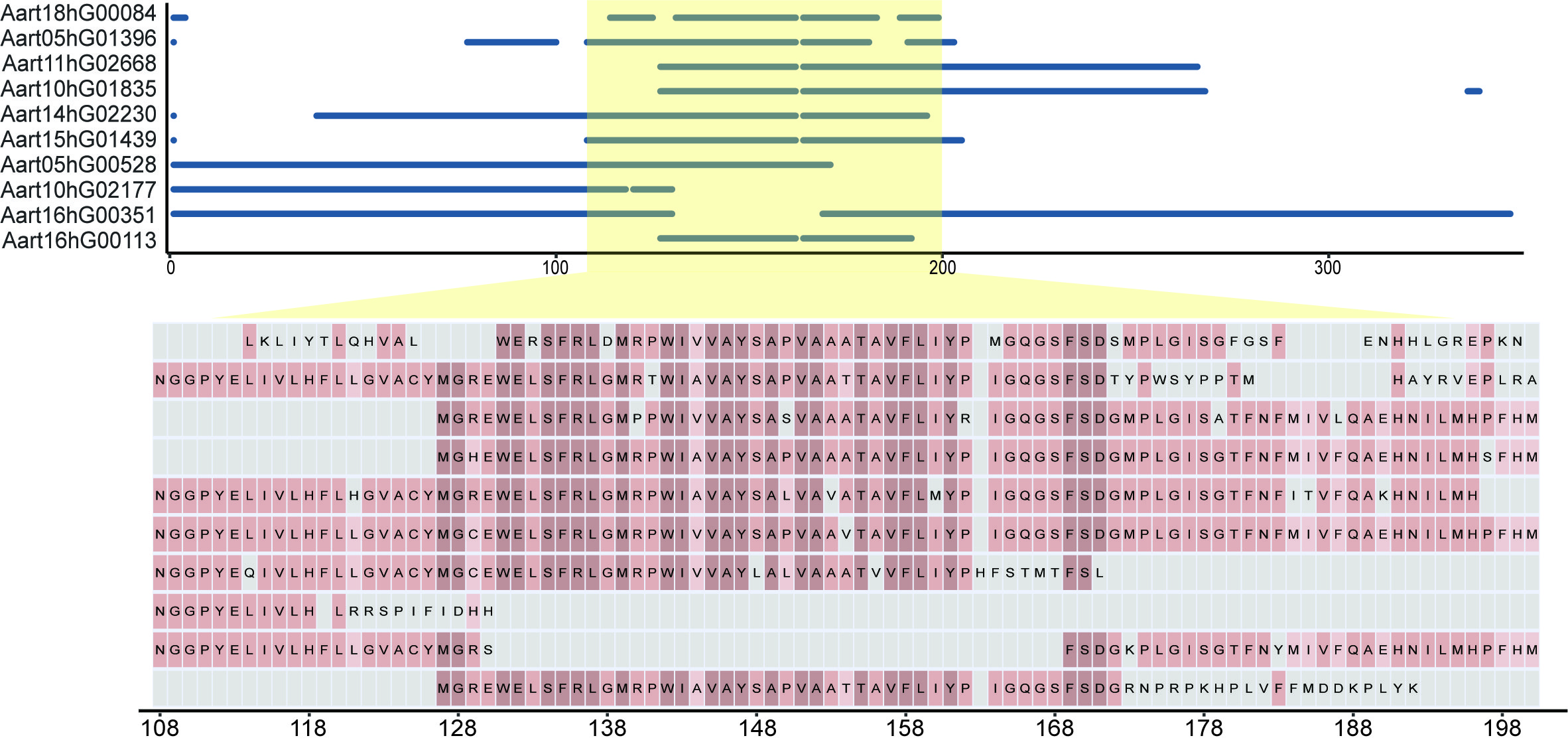

**Supplementary Fig. 10. Alignment of the 10 *psbA* genes.** Blue segments represent the aligned protein sequences. The yellow regions indicate the key coding segments of *psbA*. Numbers on the X-axis indicate the amino acid positions in the alignment.

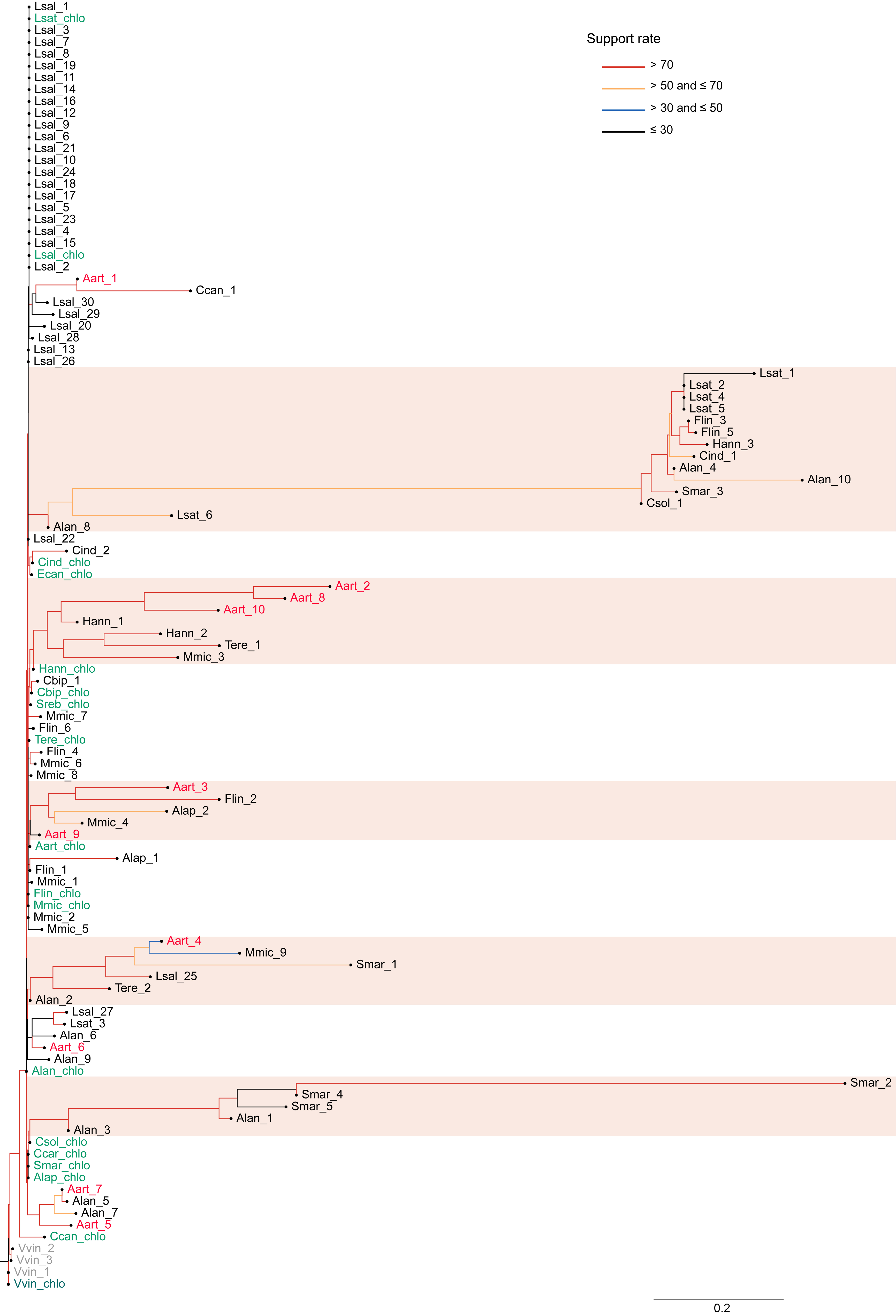

**Supplementary Fig. 11. Phylogenetic relationships of nuclear and chloroplast *psbA* genes**. The phylogenetic tree includes both nuclear- and chloroplast-encoded *psbA* genes from Asteraceae species. Genes highlighted in green represent chloroplast-encoded *psbA*, whereas genes shown in black correspond to nuclear-encoded *psbA*. Branches are colored according to node support rates: red, support >70%; orange, support >50% and ≤70%; blue, support >30% and ≤50%; and black, support ≤30%. Species names are abbreviated using the first letter of the genus followed by the first three letters of the species epithet (e.g. *A. artemisiifolia* is transformed to Aart), and numbers following underscores indicate the Nth *psbA* gene identified in that species. Branches enclosed within pink rectangles represent putative chloroplast-to-nucleus transfer events of *psbA*.

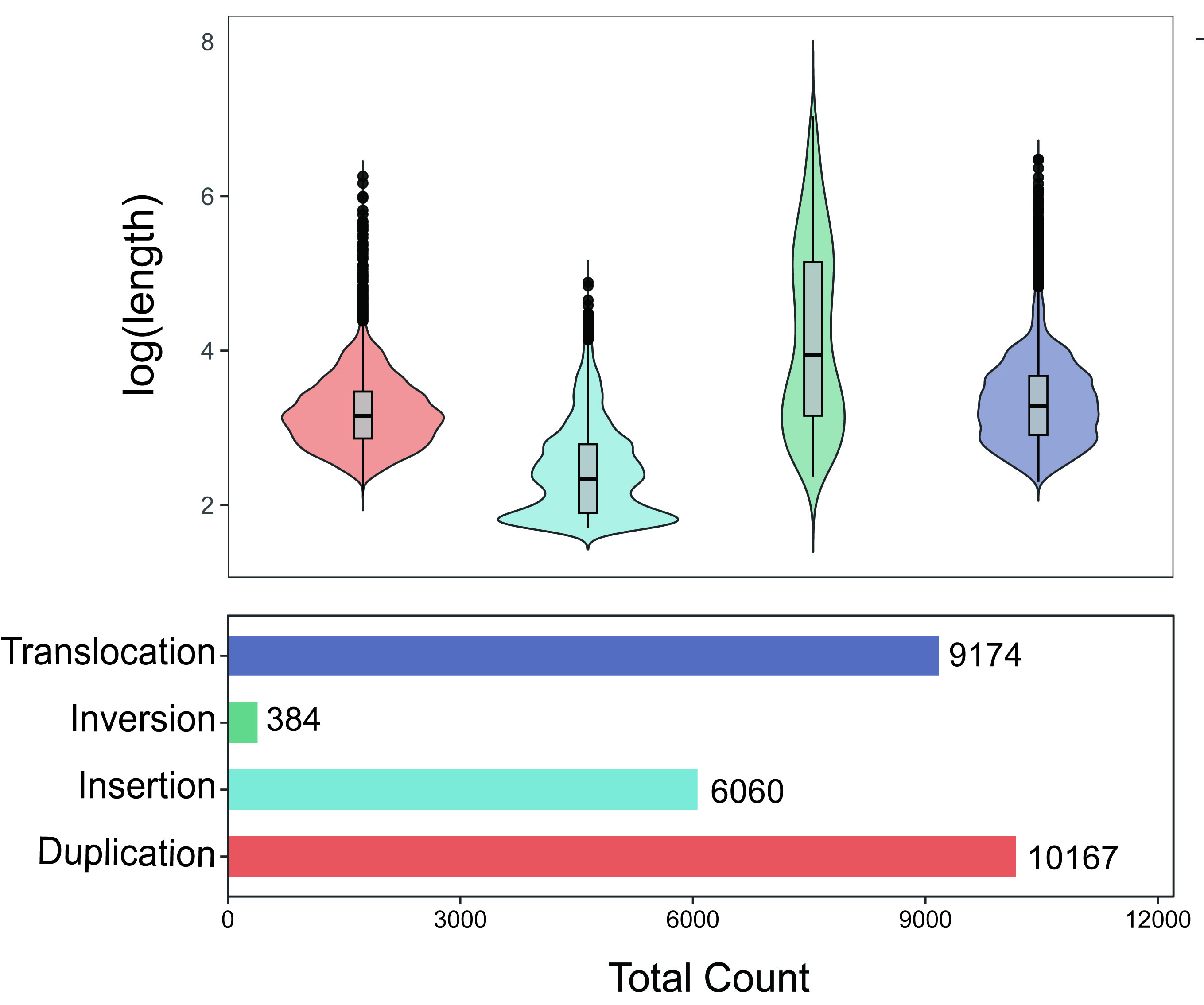

**Supplementary Fig. 12. Length and abundance distributions of different SV types.** Top panel, length distribution of SVs (the X-axis represents the SV type; the Y-axis represents the SV length). Bottom panel, distribution of the abundance of SVs (the X-axis represents the number of SVs; the Y-axis represents the SV type).

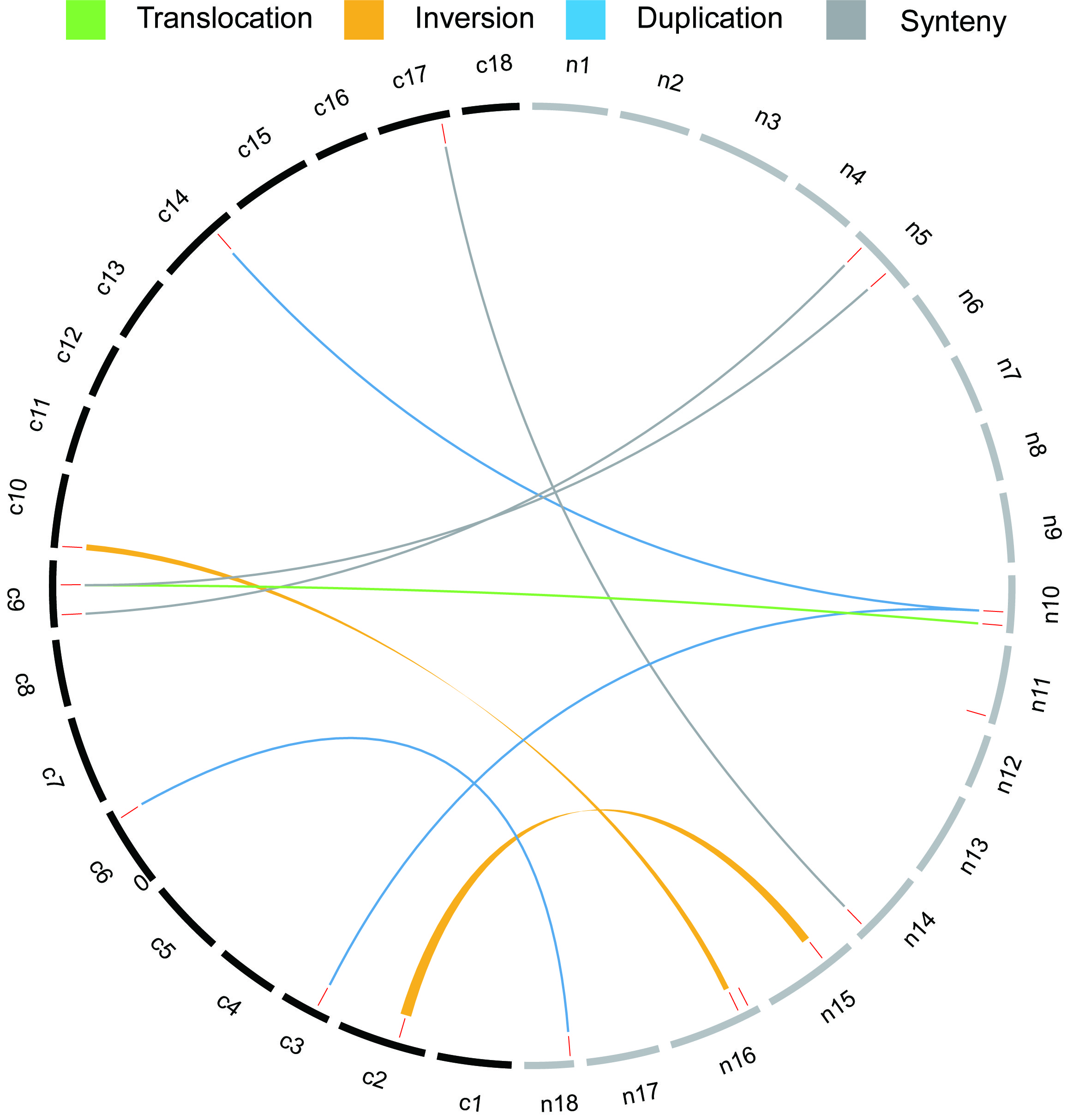

**Supplementary Fig. 13. Genomic locations of psbA genes and the SVs involving these genes in the genomes of plants from China and North America**. c1–c18 denote chromosomes of the genome from China, and n1–n18 denote those of the genome from the North American region. Red, psbA genes; yellow, inversions; green, translocations; blue, duplications; orange, insertions; grey, syntenic regions.

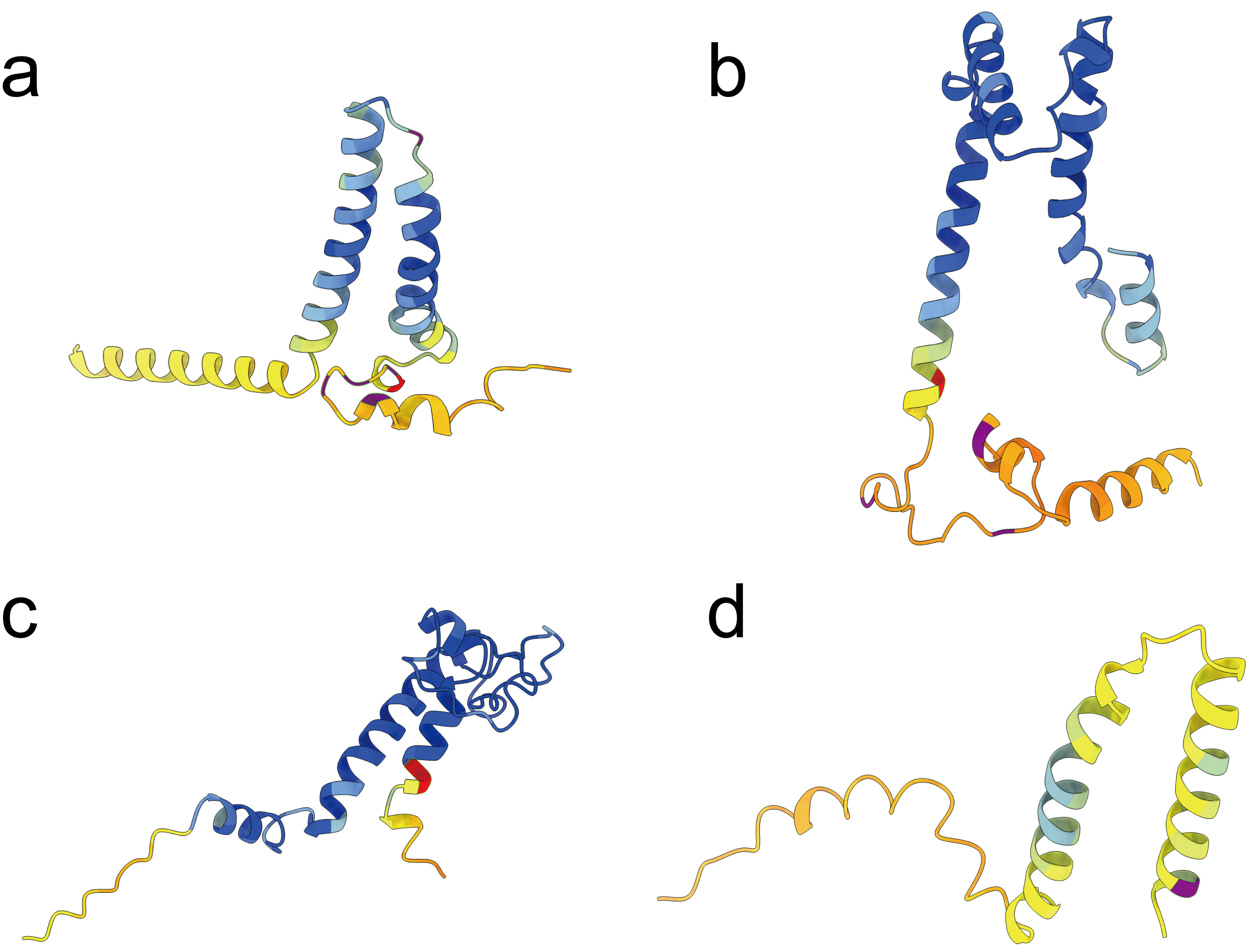

**Supplementary Fig. 14. AlphaFold-predicted protein structures with positively selected sites identified by PAML**. Predicted three-dimensional protein structures are shown for four candidate proteins. (a: Aart05hG01396. b: Aart10hG01835. c: Aart10hG02177. d:Aart18hG00084). Structural models were colored according to the AlphaFold per-residue confidence score, predicted local distance difference test (pLDDT), with blue indicating high-confidence regions and yellow to orange indicating lower-confidence regions. Positively selected amino acid sites inferred by PAML branch-site analysis are highlighted on the structures, with red indicating sites supported at the 99% confidence level and purple indicating sites supported at the 95% confidence level.

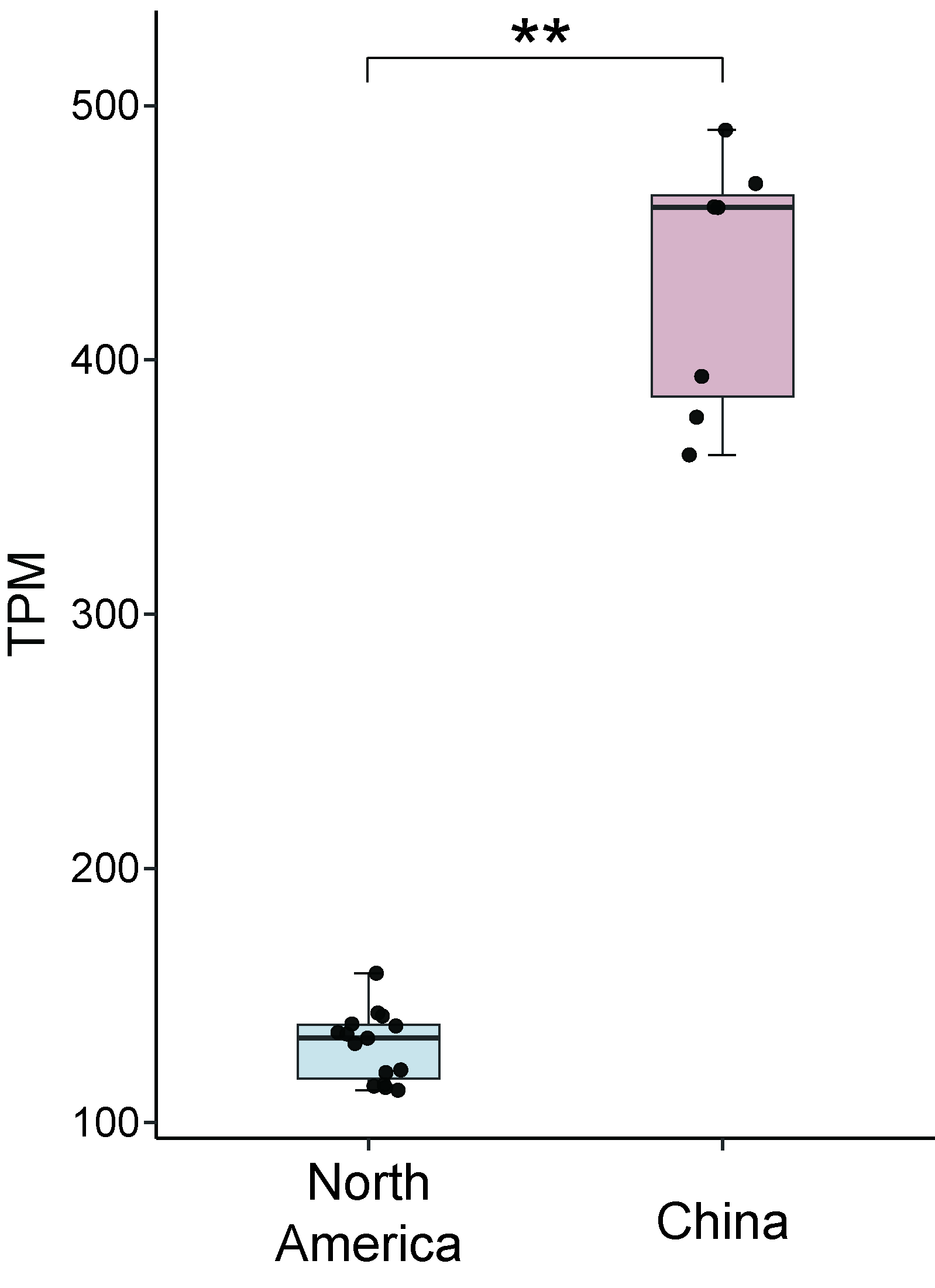

**Supplementary Fig. 15.**  **Expression levels of *psb27* in native (North America) and invasive (China) populations.** Boxplot of TPM-normalized expression levels of *psb27*. Expression is higher in invasive populations than in native populations. Asterisks indicate statistical significance (**, *P* < 0.01).

### Supplementary Table

**Supplementary Table 1.** Genome information of 16 selected species.

| Species | Number of chromosomes | Length (Mb) | Number of genes | Source | BUSCO |
| --- | --- | --- | --- | --- | --- |
| *Ambrosia artemisiifolia* | 2n = 36 | 1,069 | 49,445 | This study | C:96.4%,F:0.3%,M:3.3%,n:2326,E:14.0% |
| *Arctium lappa* | 2n = 36 | 1,787 | 32,771 | 10.1111/1755-0998.13547 | C:98.8%,F:0.0%,M:1.2%,n:2326,E:13.1% |
| *Atractylodes lancea* | 2n = 24 | 4,009 | 48,492 | 10.1093/hr/uhae167 | C:92.5%,F:0.8%,M:6.7%,n:2326,E:11.0% |
| *Centaurea solstitialis* | 2n = 16 | 765 | 34,323 | 10.1093/gbe/evae243 | C:93.4%,F:0.8%,M:5.8%,n:2326,E:15.7% |
| *Chrysanthemum indicum* | 2n = 18 | 3,085 | 68,186 | 10.1111/tpj.16854 | C:98.4%,F:0.0%,M:1.5%,n:2326,E:16.7% |
| *Cosmos bipinnatus* | 2n = 24 | 1,015 | 46,076 | 10.1093/gigascience/giae032 | C:96.6%,F:0.3%,M:3.1%,n:2326,E:15.4% |
| *Cynara cardunculus var. scolymus* | 2n = 34 | 725 | 30,288 | 10.1038/srep19427 | C:98.5%,F:0.3%,M:1.2%,n:2326,E:11.5% |
| *Erigeron canadensis* | 2n = 18 | 426 | 28,703 | 10.1002/ps.5753 | C:97.9%,F:0.2%,M:1.9%,n:2326,E:23.3% |
| *Flaveria linearis* | 2n = 36 | 1,655 | 38,652 | 10.1038/s41467-025-56901-y | C:94.8%,F:0.5%,M:4.7%,n:2326,E:11.7% |
| *Helianthus annuus* | 2n = 34 | 3,010 | 83,308 | 10.1038/nature22380 | C:97.8%,F:0.2%,M:2.1%,n:2326,E:6.5% |
| *Lactuca saligna* | 2n = 20 | 2,166 | 42,908 | 10.1111/tpj.16212 | C:93.1%,F:0.7%,M:6.2%,n:2326,E:8.1% |
| *Lactuca sativa* | 2n = 18 | 2,391 | 47,854 | 10.1038/ncomms14953 | C:98.7%,F:0.1%,M:1.2%,n:2326,E:7.8% |
| *Mikania micrantha* | 2n = 38 | 1,791 | 46,351 | 10.1038/s41467-019-13926-4 | C:95.5%,F:0.3%,M:4.2%,n:2326,E:11.8% |
| *Silybum marianum* | 2n = 34 | 694 | 53,552 | 10.1038/s41597-024-03178-3 | C:98.5%,F:0.1%,M:1.3%,n:2326,E:11.6% |
| *Stevia rebaudiana* | 2n = 22 | 1,416 | 44,143 | 10.1038/s41438-021-00565-4 | C:97.1%,F:0.3%,M:2.6%,n:2326,E:10.9% |
| *Tagetes erecta* | 2n = 24 | 707 | 33,824 | 10.1016/j.hpj.2023.04.001 | C:94.7%,F:0.5%,M:4.9%,n:2326,E:8.3% |

**Supplementary Table 2.** Primers for 10 *psbA* genes.

| Gene ID | Number | Direction | Sequence |
| --- | --- | --- | --- |
| Aart10hG01835 | 1 | F | ATCGCTATAACTAACTCCATTG |
|  |  | R | AATCTTGGTTCAGGCTCTT |
|  | 2 | F | TGCTCGAACCTTGTGCTTGA |
|  |  | R | GATTGGGTTGGTGGCTGGTA |
| Aart10hG02177 | 1 | F | ATTGGATGGTTTGGCGTTTTGAT |
|  |  | R | TCCCATCCAATTAAAAAGGACCA |
| Aart11hG02668 | 1 | F | AGTTATGGACCCTTCTTTGG |
|  |  | R | TATTGTGCCCTTCGCTTG |
|  | 2 | F | GGGTCGGTCAAATCATCTGC |
|  |  | R | TGTGCCCTTCGCTTGTATTTC |
|  | 3 | F | CCTTTAGCGTAGCAGGAGCAG |
|  |  | R | TAGGCCAAAATAACCATGAGC |
| Aart14hG02230 | 1 | F | TGGATAGTTTGGCGTTTT |
|  |  | R | GTGGGTCAAGCATCGTCT |
|  | 2 | F | GCTGCACCAATTTCCATTCGA |
|  |  | R | CGTGGGTCAAGCATCGTCTTA |
| Aart15hG01439 | 1 | F | ACTGGATAACCAACACCGAAAA |
|  |  | R | GAAGAGTAACGCCACATCACC |
| Aart16hG00113 | 1 | F | AACATGGTCGACTAAGTTGCCTTAACCA |
|  |  | R | CTGAATATGCAACAGCAATCCAAGGTCG |
| Aart16hG00351 | 1 | F | GCGACTGCTGTTTTCTTGATCTACCCAA |
|  |  | R | TCCAACTTTCAGCAGAACCTACCTTCAT |
| Aart18hG00084 | 1 | F | CCAAAATCAAAAGAGCGATTGGG |
|  |  | R | CAAACTCACACACGCCCTAC |
| Aart05hG01396 | 1 | F | TTCCAACATCATCTGAACAC |
|  |  | R | AGAAAACAGCAGTCGTAGC |
|  | 2 | F | ACGACTAACAGCCCTCCTCA |
|  |  | R | CTAAGCTCCCACTCACGACC |
| Aart05hG00528 | 1 | F | TGAAAATTTGTGCGCTTGGGA |
|  |  | R | TGACTCATTTACCCTCCTAGCA |

**Supplementary Table 3.** Transcriptome information of selected samples in this study.

| Sample Name | Run | Population | Location |
| --- | --- | --- | --- |
| MDJ1-J | SRR28099105 | MDJ (High Lattitude) | 44.60°N, 129.68°E |
| MDJ2-J | SRR28099082 | MDJ (High Lattitude) |  |
| MDJ3-J | SRR28099051 | MDJ (High Lattitude) |  |
| DD1-J | SRR28099048 | DD | 40.18°N, 124.32°E |
| DD2-J | SRR28099101 | DD |  |
| DD3-J | SRR28099098 | DD |  |
| WP1-J | SRR28099095 | WP | 39.98°N, 116.01°E |
| WP2-J | SRR28099091 | WP |  |
| WP3-J | SRR28099088 | WP |  |
| WH1-J | SRR28099085 | WH | 31.22°N, 118.37°E |
| WH2-J | SRR28099081 | WH |  |
| WH3-J | SRR28099078 | WH |  |
| HG1-J | SRR28099075 | HG | 30.46°N, 114.93°E |
| HG2-J | SRR28099073 | HG |  |
| HG3-J | SRR28099070 | HG |  |
| NC1-J | SRR28099068 | NC | 28.68°N, 115.83°E |
| NC2-J | SRR28099066 | NC |  |
| NC3-J | SRR28099064 | NC |  |
| FK1-J | SRR28099062 | FK (Low Lattitude) | 23.45°N, 111.50°E |
| FK2-J | SRR28099057 | FK (Low Lattitude) |  |
| FK3-J | SRR28099054 | FK (Low Lattitude) |  |

**Supplementary Table 4.** Chromosomes length distribution results of *Ambrosia artemisiifolia*.

| **Group** | **Number** | **Length(bp)** |
| --- | --- | --- |
| Hic_asm_1 | 1 | 57,770,234 |
| Hic_asm_2 | 4 | 53,936,972 |
| Hic_asm_3 | 4 | 72,978,263 |
| Hic_asm_4 | 3 | 48,848,854 |
| Hic_asm_5 | 3 | 55,474,205 |
| Hic_asm_6 | 1 | 45,146,159 |
| Hic_asm_7 | 2 | 45,903,895 |
| Hic_asm_8 | 4 | 45,199,631 |
| Hic_asm_9 | 3 | 53,416,110 |
| Hic_asm_10 | 3 | 44,185,251 |
| Hic_asm_11 | 1 | 60,793,815 |
| Hic_asm_12 | 2 | 41,146,388 |
| Hic_asm_13 | 2 | 64,317,445 |
| Hic_asm_14 | 3 | 59,003,186 |
| Hic_asm_15 | 4 | 74,437,777 |
| Hic_asm_16 | 4 | 72,684,925 |
| Hic_asm_17 | 2 | 56,107,779 |
| Hic_asm_18 | 2 | 37,903,052 |
| Total | 48 | 989,253,941 (92.55%) |

**Supplementary Table 5.** Assessing *Ambrosia artemisiifolia* genome completeness with BUSCO.

| **Species** | **BUSCO notation assessment results** |
| --- | --- |
| *Ambrosia artemisiifolia* | C:96.4%[S:84.6%,D:11.8%],F:0.3%,M:3.3%,n:2326,E:14.0% |

Size: genome size;

BUSCO notation: C, complete BUSCOs; S, complete single-copy BUSCOs; D: Complete Duplicated BUSCOs; F: Fragmented BUSCOs; M: Missing BUSCOs; n: Total BUSCO groups searched.

**Supplementary Table 6.** RNA seq of different tissues of *Ambrosia artemisiifolia*.

| Tissue | File name | Size (Mb) |
| --- | --- | --- |
| Leaf | MDJ6-3_leaf_FRAS210098468-1r_1.fq.gz | 1,557 |
|  | MDJ6-3_leaf_FRAS210098468-1r_2.fq.gz | 1,615 |
| Flower | MDJ6-3_flower_FRAS210098467-1r_2.fq.gz | 1,605 |
|  | MDJ6-3_flower_FRAS210098467-1r_1.fq.gz | 1,552 |
| Root | MDJ6-3_root_FRAS210098465-1r_1.fq.gz | 1,521 |
|  | MDJ6-3_root_FRAS210098465-1r_2.fq.gz | 1,580 |
| Stem | MDJ6-3_stem_FRAS210098466-1r_2.fq.gz | 1,623 |
|  | MDJ6-3_stem_FRAS210098466-1r_1.fq.gz | 1,553 |

**Supplementary Table 7.** Repetitive elements in the *Ambrosia artemisiifolia* genome.

| Transposon elements | | Length (bp) | Percent (%) |
| --- | --- | --- | --- |
| DNA | Helitron | 6,054,517 | 0.57% |
|  | Other | 39,734,182 | 3.72% |
|  | Total | 45,788,699 | 4.28% |
| LTR | Copia | 252,686,830 | 23.64% |
|  | Gypsy | 137,076,806 | 12.82% |
|  | Other | 58,652,329 | 5.49% |
|  | Total | 448,415,965 | 41.95% |
| LINE | | 40,039,792 | 3.75% |
| SINE | | 1,853,713 | 0.17% |
| Unknown | | 23,515,626 | 2.20% |
| Total | | 559,613,795 | 52.36% |

**Supplementary Table 8.**  Prediction of *Ambrosia artemisiifolia* genome structure.

| **Gene set** | | **Number** | **Average gene length (bp)** | **Average CDS length (bp)** | **Average exons per gene** | **Average exon length (bp)** | **Average intron length (bp)** |
| --- | --- | --- | --- | --- | --- | --- | --- |
| *De novo* | Augustus | 57,363 | 2,612.45 | 964.76 | 4.03 | 241.19 | 540.94 |
|  | GlimmerHMM | 107,248 | 8,094.22 | 566.81 | 2.97 | 202.38 | 3,810.18 |
|  | Geneid | 97,504 | 4,509.39 | 683.86 | 3.95 | 173.13 | 1,294.37 |
|  | Genscan | 73,066 | 8,901.18 | 956.47 | 5.19 | 184.29 | 1,896.30 |
| Homolog | *Arabidopsis thaliana* | 1,942 | 2,640.32 | 990.67 | 5.07 | 195.30 | 405.04 |
|  | *Erigeron canadensis* | 10,123 | 3,463.13 | 1,298.45 | 6.19 | 209.77 | 417.10 |
|  | *Artemisia annua* | 11,409 | 3,084.13 | 1,165.48 | 5.45 | 214.00 | 431.53 |
|  | *Lactuca saligna* | 8,284 | 3,500.21 | 1,296.78 | 6.30 | 205.97 | 416.06 |
|  | *Helianthus annuus* | 35,160 | 2,458.65 | 1,069.50 | 4.04 | 264.85 | 457.24 |
|  | *Mikania micrantha* | 28,261 | 2,405.27 | 1,137.92 | 3.66 | 310.64 | 475.89 |
| RNA-seq | Cufflinks | 61,767 | 5,145.86 | 1,765.96 | 5.76 | 306.72 | 710.43 |
|  | PASA | 65,716 | 4,346.11 | 1,563.49 | 5.17 | 302.49 | 667.48 |
| EVM | | 59,563 | 3,071.14 | 963.39 | 4.20 | 229.37 | 658.64 |
| PASA-update | | 59,950 | 3,257.54 | 1,110.13 | 4.27 | 259.82 | 656.17 |
| Final set | | 49,445 | 3,642.04 | 1,248.20 | 4.69 | 266.06 | 648.49 |

**Supplementary Table 9.** Functional annotation of the Ambrosia artemisiifolia genome.

| Database | | Number of annotated genes | Percentage of genes (%) |
| --- | --- | --- | --- |
| NR | | 39,036 | 78.95% |
| Swiss-Prot | | 30,650 | 61.99% |
| KEGG | | 28,992 | 58.63% |
| InterPro | All | 46,366 | 93.77% |
|  | Pfam | 30,367 | 61.41% |
|  | GO | 24,895 | 50.35% |
| Annotated | | 47,259 | 95.58% |
| Total | | 49,445 | - |

**Supplementary Table 10.** Synteny region of 10 *psbA* gene between China and North American genome.

| Gene ID | China | | | | | North America | | |
| --- | --- | --- | --- | --- | --- | --- | --- | --- |
|  | Chromosome | Gene start | Gene end | Synteny start | Synteny end | Chromosome | Synteny start | Synteny end |
| Aart16hG00351 | Hic_asm_16 | 15088970 | 15090041 | 13800988 | 18246345 | chromosome10 | 63048 | 4851210 |
| Aart10hG01835 | Hic_asm_10 | 28210639 | 28213863 | 28211567 | 28212210 | chromosome14 | 46279726 | 46280367 |
| Aart14hG02230 | Hic_asm_14 | 50732450 | 50732988 | 50729540 | 50733725 | chromosome17 | 47869224 | 47874714 |
| Aart15hG01439 | Hic_asm_15 | 22306726 | 22307022 | 20606692 | 27234629 | chromosome2 | 17811859 | 26731470 |
| Aart10hG01835 | Hic_asm_10 | 28210639 | 28213863 | 28210969 | 28211566 | chromosome3 | 10983198 | 10983798 |
| Aart18hG00084 | Hic_asm_18 | 2444940 | 2445915 | 2445834 | 2447072 | chromosome6 | 54692603 | 54693845 |
| Aart05hG00528 | Hic_asm_5 | 9856493 | 9857008 | 9855810 | 9859652 | chromosome9 | 8874900 | 8878706 |
| Aart10hG02177 | Hic_asm_10 | 38779002 | 38779391 | 38779036 | 38779666 | chromosome9 | 32178789 | 32179420 |
| Aart05hG01396 | Hic_asm_5 | 37245114 | 37246500 | 37245168 | 37246548 | chromosome9 | 32277802 | 32279172 |
| Aart11hG02668 | Hic_asm_11 | 56130030 | 56130449 | \ | | | | |
| Aart16hG00113 | Hic_asm_16 | 6627219 | 6634145 |  |  |  |  |  |

**Supplementary Table 11.** Branch test of positive selection along *psbA* branches.

| Model comparison | lnℓ | df | 2Δℓ | chi-square test p-value |
| --- | --- | --- | --- | --- |
| Null model (M0, unrooted tree) | -17151.58383 | 1 | 21.818472 | 1.50E-06 |
| Alternative model (branch model, ragweed *psbA* Aart05hG01396 as foreground,unrooted tree) | -17140.67459 |  |  |  |
| Null model (M0, unrooted tree) | -17148.16032 | 1 | 22.344188 | 1.14E-06 |
| Alternative model (branch model, ragweed *psbA* Aart10hG01835 as foreground,unrooted tree) | -17136.98822 |  |  |  |
| Null model (M0, unrooted tree) | -17149.49781 | 1 | 10.548462 | 5.81E-04 |
| Alternative model (branch model, ragweed *psbA* Aart10hG02177 as foreground,unrooted tree) | -17144.22358 |  |  |  |
| Null model (M0, unrooted tree) | -17150.46181 | 1 | 8.34802 | 1.93E-03 |
| Alternative model (branch model, ragweed *psbA* Aart18hG00084 as foreground,unrooted tree) | -17146.2878 |  |  |  |
